# When color matters: Fluorescent lipid dyes modulate the structure and function of mRNA lipid nanoparticles

**DOI:** 10.64898/2026.12.18.775082

**Authors:** Yun Zhang, Shuya Zang, Oscar Escalona-Rayo, Dennis Aschmann, Karl Bertram, Indira Tekkali, Georg Bunzel, Lucie Sancey, Alexander Kros

**Author notes:** These authors contributed equally: Yun Zhang, Shuya Zang.

## Abstract

Fluorescent lipid dyes are widely used to track lipid nanoparticles (LNPs) uptake, trafficking and biodistribution, yet they are commonly assumed to be passive reporters of nanoparticle behavior. Here we show that this assumption does not hold for mRNA-LNPs. A systematic survey of studies published in 2023–2024 revealed marked variation in dye identity and molar percentage, and incomplete reporting of labelling conditions. To test whether such differences are functionally neutral, we generated a 39-formulation EGFP mRNA-LNP library combining three ionizable lipids (ALC-0315, DLin-MC3-DMA, SM-102) with DiI, DiD or DiR at commonly used molar percentages. Dye incorporation up to 0.5 mol% did not substantially change hydrodynamic diameter, polydispersity, surface potential or mRNA encapsulation efficiency. Nevertheless, dye identity and loading altered EGFP expression across four cell lines in a formulation- and cell type-dependent manner, with higher loading (particularly 0.5 mol%) and DiR or DiD generally reducing expression most. Cryo-TEM of the ALC-0315 series at pH 7.4 and 6.0 revealed dye-dependent changes in particle morphology distributions and in their response to acidification, and intracellular mRNA levels differed with time and cell type, yet no single parameter consistently explained the expression changes. In zebrafish, labelling altered whole-body EGFP expression and, in some cases, its spatial pattern. In mice, higher dye loading generally lowered hepatic luciferase expression, and raising DiR from 0.2 to 0.5 mol% shifted apparent LNP accumulation from liver towards spleen. These results identify fluorescent lipid dyes as active formulation variables rather than inert labels and support stricter validation and reporting of dye-labeled LNPs.

## Introduction

Lipid nanoparticles (LNPs) have become a leading non-viral platform for RNA delivery, enabling clinical applications ranging from siRNA therapeutics to mRNA vaccines and emerging genome-editing approaches.^1–4^ Across these applications, delivery outcomes depend not only on the intrinsic activity of the RNA cargo,^5–7^ but also on where LNPs distribute, which cells they enter and whether intracellular trafficking leads to productive RNA release.^8–11^ Reliable methods to track LNP uptake and biodistribution are therefore essential for linking formulation design to biological activity.

Fluorescent lipid labeling is widely used for this purpose because its spectral diversity allows experiments to be adapted to flow cytometry, confocal microscopy and whole-animal imaging. ^12–15^ Lipophilic carbocyanine dyes such as DiI, DiD and DiR, which span the orange-red to near-infrared range, are widely used to label LNPs.^16,17^ Dye selection and loading are guided mainly by optical requirements, including signal intensity, spectral compatibility with the detection platform and the longer-wavelength emission needed for deep-tissue imaging.^12^ As a result, different dyes and molar percentages are frequently used across experimental settings.^16^ This use of dyes implicitly assumes that the fluorescent label reports nanoparticle behavior without substantially altering it.

This assumption may not always hold. LNPs are compositionally and structurally sensitive nanostructures, and their delivery potency can be influenced by lipid composition as well as preparation and manufacturing conditions that govern particle self-assembly and internal organization.^18–23^ Fluorescent lipid dyes are themselves hydrophobic amphiphiles that partition into lipid assemblies and may perturb their local membrane environment, including lipid packing or probe-dependent surface interactions. ^24–26^ In addition, dye dissociation can cause fluorescent signals to reflect the distribution of the dye rather than that of the nanoparticles.^27–29^ This is particularly relevant for mRNA-LNPs, where fluorescence is often used to infer uptake or biodistribution, while the key biological endpoint is productive mRNA translation. To our knowledge, the effect of fluorescent lipid dye identity and loading on functional mRNA delivery has not been systematically compared across formulations, cell types and *in vivo* models.

Here, we systematically evaluated whether fluorescent lipid dyes are functionally neutral in LNP-mediated mRNA delivery. We first surveyed recent nucleic acid-loaded LNP studies to determine how lipid dyes and dye molar percentages are used and reported. We then prepared a 39-formulation library of EGFP mRNA-LNPs based on three clinically relevant ionizable lipids, ALC-0315, DLin-MC3-DMA (MC3) and SM-102, each labeled with the carbocyanine dyes DiI, DiD or DiR at 0 to 0.5 mol%. By comparing physicochemical properties, *in vitro* EGFP expression across four cell types and *in vivo* expression in zebrafish embryos, we show that dye identity and dye loading can bias mRNA-LNP performance even when conventional characterization appears unchanged. To explore structural contributions, selected ALC-0315 LNPs were examined by cryo-TEM at pH 7.4 and 6.0, together with intracellular mRNA quantification and exploratory structure–activity correlation analysis. Finally, we evaluated firefly luciferase mRNA-LNPs in mice to assess how labeling affects hepatic protein expression and relative organ fluorescence. Finally, firefly luciferase mRNA-LNPs were evaluated in mice to investigate the effects of fluorescent lipid labeling on protein expression and relative organ fluorescence distribution. Our findings highlight fluorescent lipid dyes as an important but often overlooked formulation variable that should be considered when interpreting LNP tracking and functional delivery studies.

## Results

### Fluorescent lipid dye identity and labeling amount vary widely across nucleic acid-loaded LNP studies

To evaluate how fluorescent lipid dyes are used to track nucleic acid-loaded lipid nanoparticles, we systematically searched PubMed for studies published between 1 January 2023 and 31 December 2024. The initial search identified 2205 records (**Figure 1A**). After excluding duplicates, reviews, non-LNP studies, non-nucleic-acid LNP studies, studies using dye-labeled cargo, studies without dye labeling and other non-eligible records, 162 manuscripts were retained for descriptive analysis (**Figure 1B, Figure S1**).

**Figure 1.**
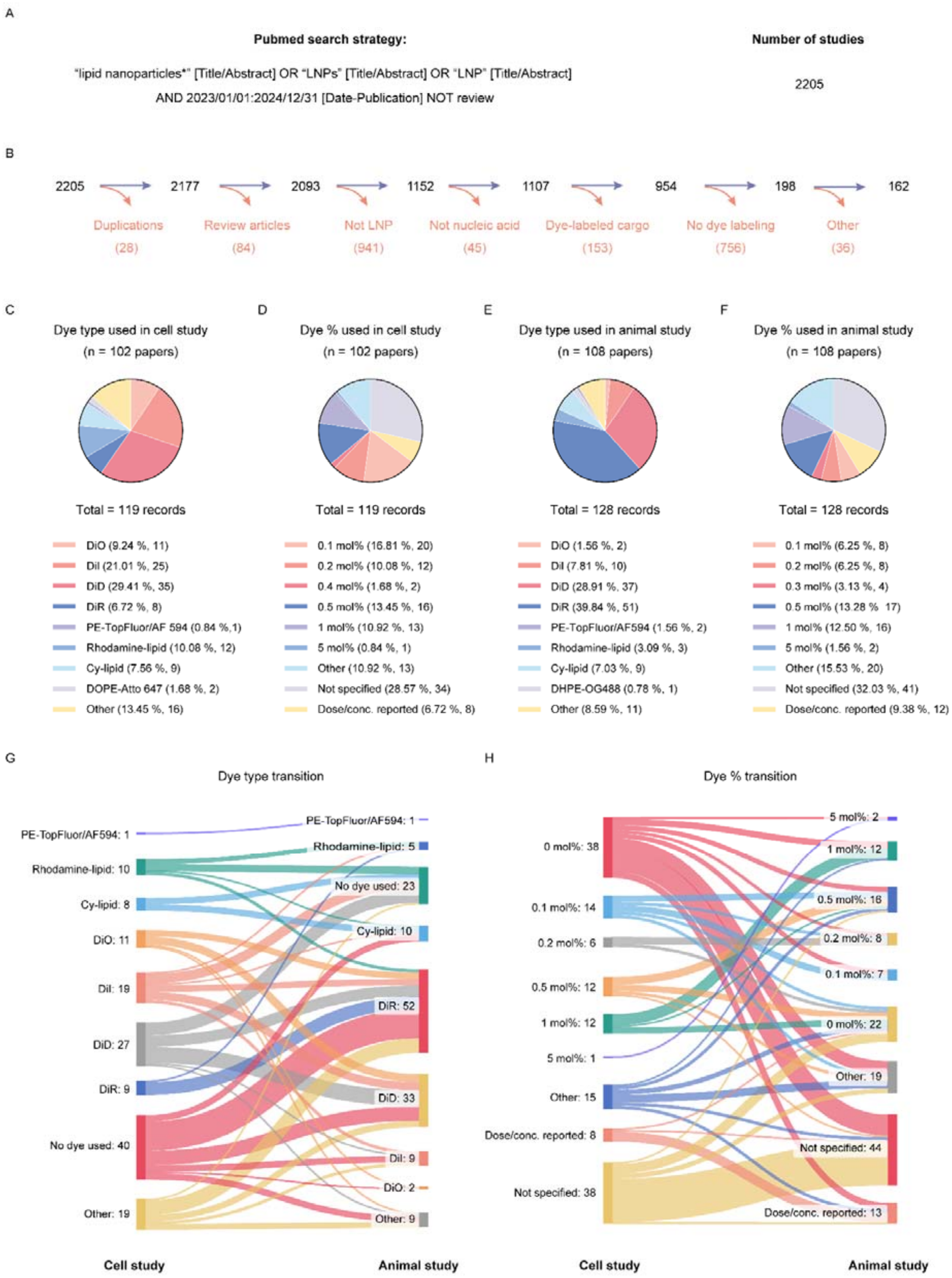
Systematic literature survey of fluorescent lipid dye uses in nucleic acid-loaded LNP studies. (A). PubMed search strategy used to identify studies published between 1 January 2023 and 31 December 2024. The search identified 2205 records. (**B**) Overview of the literature screening and selection process. After duplicate removal and exclusion of reviews, non-LNP studies, studies not involving nucleic acid-loaded LNPs, studies using dye-labeled cargo, studies without lipid dye labelling and other non-eligible records, 162 manuscripts were retained for descriptive analysis. (**C**) Distribution of fluorescent lipid dye identities reported in cell-based LNP tracking experiments. (**D**) Distribution of reported dye molar percentages in cell-based LNP tracking experiments. (**E**) Distribution of fluorescent lipid dye identities reported in animal LNP tracking experiments. (**F**) Distribution of reported dye molar percentages in animal LNP tracking experiments. (**G**) Transition analysis comparing fluorescent lipid dye identity between paired cell-based and animal experiments from the same study. (**H**) Transition analysis comparing dye molar percentage between paired cell-based and animal experiments from the same study.

Among the 162 included manuscripts, 102 reported cell-based experiments involving LNP tracking, yielding 119 dye-use records (**Figure 1C, D**). The number of records exceeded the number of manuscripts because some studies used more than one dye or labeling strategy. DiD was the most frequently reported lipid dye in cell studies, accounting for 29.41% of records, followed by DiI and DiO. DiR was also observed in cell studies, although this far-red dye is more commonly used for *in vivo* imaging. Dye-labeling percentage was not reported, as 28.57% of cell-study records did not specify the dye percentage used. Among records with a defined molar percentage, 0.1 mol% and 0.5 mol% were commonly used.

Animal studies were reported in 108 of 162 included papers, corresponding to 108 dye-use records (**Figure 1E, F**). Unlike cell studies, animal studies showed a clear preference for DiR, which accounted for 39.84% of records. DiD was the second most frequently used dye, accounting for 28.91%, whereas DiI represented 7.81%. Reporting of dye-labeling amount was also incomplete in animal studies, with 32.03% of records not specifying the amount of dye incorporated into the LNPs. Among records with reported dye amounts, 0.5 mol% and 1 mol% were the most common choice.

We next examined whether studies used the same dye-labeling strategy in cell and animal experiments. For this transition analysis, only studies containing both cell and animal experiments were included. Analysis of dye identity showed that dye identity often changed between cell and animal experiments (**Figure 1G, Table S1**). Among records using carbocyanine dyes, only 32.8% of paired records used the same dye in both settings, whereas 67.2% changed dye when moving from cell to animal studies. The most notable shift was towards DiR use in animal studies, including from cell-study records in which no lipid dye was used.

A similar pattern was observed for dye-labeling amount (**Figure 1H, Table S2**). Among records using 0–5% dye labeling, only 25.3 % of paired records retained the same dye-percentage across both experimental settings. A substantial proportion of paired records had unspecified dye amounts in at least one setting, highlighting incomplete reporting of dye-labeling conditions. Together, these findings show that both lipid dye identity and labeling amount vary substantially across nucleic acid-loaded LNP studies, with limited consistency between *in vitro* and *in vivo* experiments.

### Lipid dye incorporation preserves LNP physicochemical properties

The systematic literature survey revealed substantial variability in both fluorescent lipid dye identity and dye molar percentage across nucleic acid-loaded LNP studies, with limited consistency between *in vitro* and *in vivo* experiments. This variability raised the question of whether commonly used lipid dyes and labeling amounts are experimentally interchangeable, or whether they can alter LNP properties and downstream biological performance. To address this, we designed a defined LNP library that systematically varied three parameters: ionizable lipid identity, fluorescent lipid dye identity, and dye molar percentage.

LNPs were formulated using three ionizable lipids, ALC, MC3 and SM-102. For each ionizable lipid, three representative fluorescent lipid dyes identified in the literature survey, DiI, DiD and DiR, were incorporated at four dye molar percentages spanning commonly reported values: 0.1, 0.2, 0.3 and 0.5 mol%. DiO was excluded because it was less frequently reported and spectrally overlaps with the EGFP reporter used to assess mRNA expression. Together with the corresponding dye-free controls, this design generated 39 distinct LNP formulations (**Figure 2A**). A consistent naming strategy was applied throughout the study. For example, an LNP formulated with ALC and DiI at a 0.1 % molar ratio was designated AI0.1, whereas the corresponding dye free formulation was termed ALC-Ctrl. All formulations were derived from the same base lipid composition, and fluorescent lipid dyes were incorporated at defined molar percentages to generate LNPs with increasing dye content (**Table S3**).

**Figure 2:**
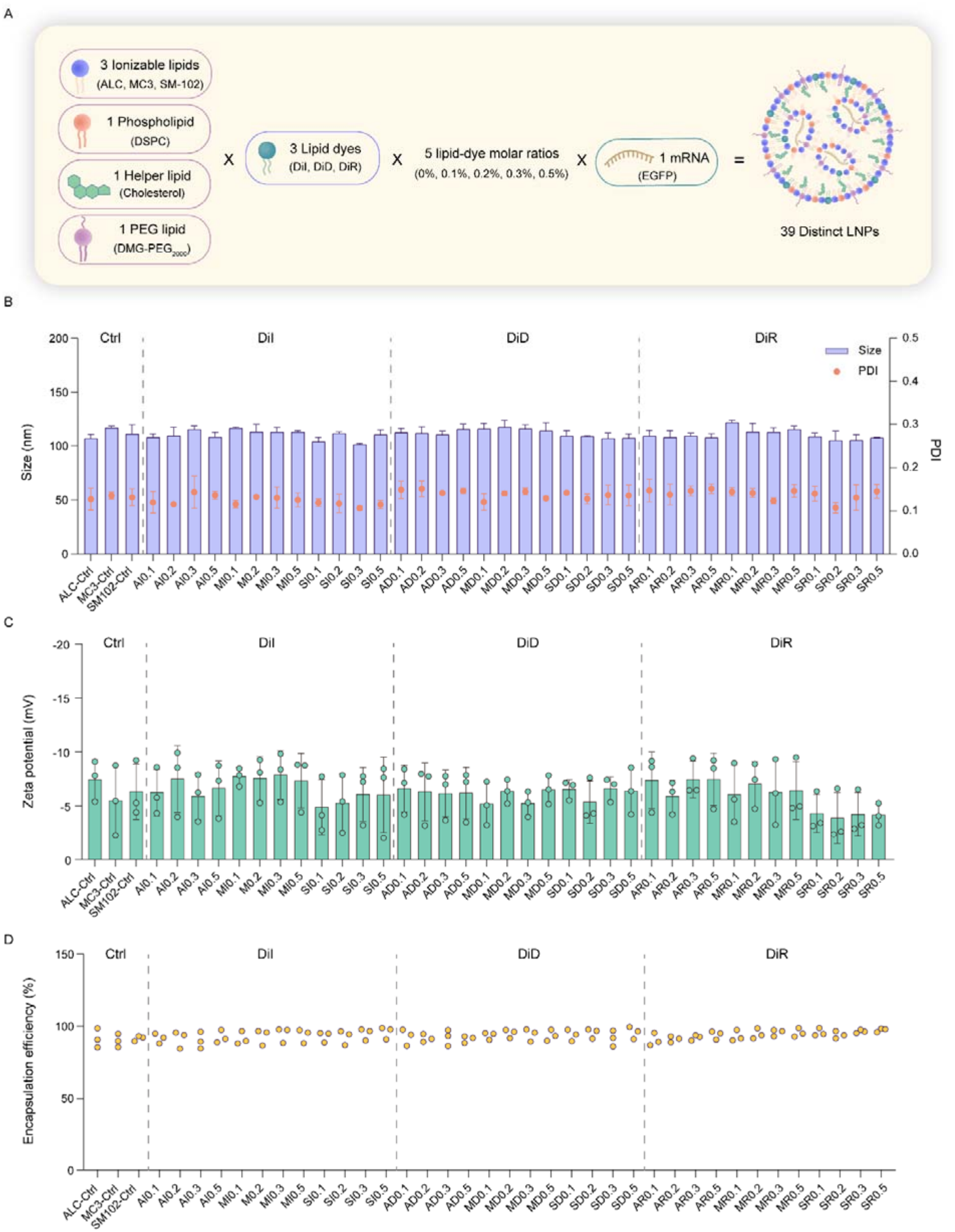
Physicochemical characterization of lipid-dye containing LNPs. **(A)** Schematic overview of the LNP library. LNPs were formulated using three ionizable lipids, ALC-0315, MC3 and SM-102. For each ionizable lipid, three fluorescent lipid dyes, DiI, DiD and DiR, were incorporated at four dye molar percentages, 0.1, 0.2, 0.3 and 0.5 mol%, together with the corresponding dye-free control, yielding 39 distinct LNP formulations. (**B**) Hydrodynamic diameter and polydispersity index (PDI) were assessed by dynamic light scattering for all formulations. (**C**) Zeta potentials were measured across LNPs with different dye and dye molar percentages. (**D**) encapsulation efficiency was quantified by the RiboGreen assay across all formulations. Data are presented as mean ± SD (n=3 independent experiments).

The particle size, polydispersity index (PDI), and surface potential of LNPs were measured by dynamic light scattering after prepared by microfluidic mixing. Across all formulations, LNPs exhibited an average hydrodynamic diameter of approximately 100 to 120 nm and PDI below 0.2 (**Figure 2B**), indicating high particle uniformity. Surface potential remained comparable among all LNP, with no clear dye-dependent shift observed (**Figure 2C**). Encapsulation efficiency of LNPs did not differ significantly across the 39 formulations and showed no apparent dependence on dye identity or dye molar percentage (**Figure 2D**). Together, these results indicate that incorporation of DiI, DiD or DiR at up to 0.5 mol% did not substantially alter the measured physicochemical properties of the LNPs, including size, PDI, surface potential and mRNA encapsulation efficiency.

### Lipid dye identity and molar percentage influence LNP-mediated EGFP expression in a cell-type-dependent manner

Having established that lipid dye incorporation did not measurably alter LNP size, PDI, surface potential, or encapsulation efficiency, we next evaluated whether dye identity and dye molar percentage affects functional mRNA delivery. DC2.4, RAW264.7, Hela, and HEK-293T cells were treated with the 39 LNP formulations at an EGFP mRNA dose of 250 ng/mL for 24 h. To facilitate comparison across dye-labeled formulations, EGFP expression was visualized as log2 fold-change relative to the matched dye-free control, allowing dye-induced increases or decreases in expression to be directly compared within each ionizable lipid background and cell type. Normalized EGFP MFI values are shown in **Figure S2**.

Despite comparable physicochemical profiles, fluorescent lipid dye identity and dye molar percentage produced clear shifts in EGFP expression across cell types and ionizable lipid backgrounds (**Figure 3A**). DC2.4 cells showed formulation and dye-dependent responses, including conditions in which dye incorporation increased EGFP expression relative to no-dye controls. In this cell line, dye identity consistently changed the transfection output across different ionizable lipid based LNPs, and dye molar fraction further shaped EGFP expression for many formulations. Notably, several MC3 and SM-102-based LNPs differed significantly when comparing 0.5% versus 0% dye within the same dye, indicating that dye loading can change the measured transfection outcome even when physicochemical properties remain unchanged (**Table S6)**.

**Figure 3:**
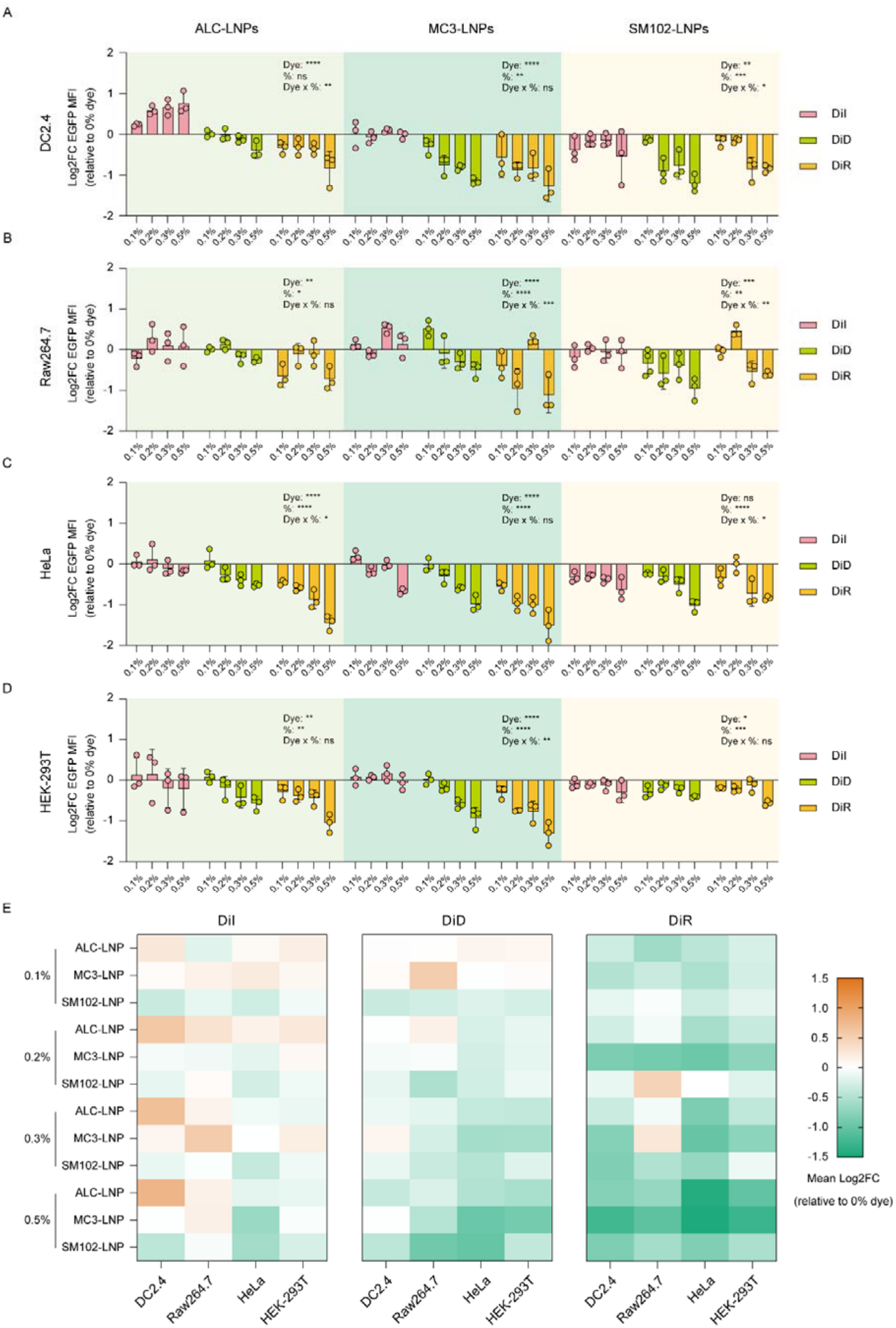
Lipid-dye identity and dye molar percentage differentially modulate LNP-mediated EGFP expression across cell types. EGFP expression in DC2.4 (**A**), RAW264.7 (**B**), HeLa (**C**) and HEK-293T cells (**D**) treated with the 39 EGFP mRNA-LNP formulations. EGFP mean fluorescence intensity (MFI) was background-subtracted using untransfected cells from the same cell line and expressed as log2 fold-change relative to the matched dye-free control. Data are shown as a function of dye molar percentage for each cell type and LNP formulation (**E**) Heatmap summary of mean log2 fold-change in EGFP MFI across dye molar percentages for each fluorescent lipid dye, stratified by cell type and LNP formulation. The dye-free condition is omitted because all values are normalized to this reference. The color scale is centered at zero, with positive values indicating increased EGFP expression and negative values indicating reduced EGFP expression relative to the dye-free control. Data are presented as mean ± SD (n=3 independent experiments). Statistical comparisons were performed using two-way ANOVA followed by Šídák-adjusted post hoc tests; ****P ≤ 0.0001, ***P ≤ 0.001, **P ≤ 0.01, *P ≤ 0.05.

In contrast to DC2.4, Hela cells displayed a more consistent sensitivity to dye loading (**Figure 3B)**. Across ALC-0315-, MC3- and SM-102-based LNPs, higher dye molar percentages generally reduced EGFP expression. This effect was most pronounced at 0.5% dye, where reductions relative to the 0% dye control were common, and the strongest decreases were most frequently associated with DiR, followed by DiD, whereas DiI tended to be closer to neutral. HEK-293T cells showed a similar overall pattern, with EGFP expression generally decreasing as dye molar percentage increased and the largest reductions most frequently observed for DiR-labeled formulations (**Figure 3C)**. RAW264.7 cells showed smaller changes at lower dye molar percentages for many formulations, whereas higher dye incorporation, particularly 0.5 mol%, more frequently reduced EGFP expression, most notably for DiD- and DiR-labeled LNPs (**Figure 3D)**.

To support these trends, pairwise comparisons were performed to assess dye molar percentage effects within each dye series and dye identity effects at fixed molar percentages. Dye molar percentage effects were evaluated by comparing dye-free controls with 0.2 and 0.5 mol% formulations, as well as 0.2 versus 0.5 mol% formulations (**Table S6, S7**). Dye identity effects were assessed by comparing DiI, DiD and DiR at the same dye molar percentage (**Table S4, S5**). Across conditions, the most frequent differences were observed for dye-free versus 0.5 mol% comparisons and for DiI versus DiR comparisons at the same dye molar percentage, although the magnitude and direction of these effects depended on both ionizable lipid identity and cell type.

A heatmap summary further highlighted these higher-order interactions, showing that dye effects were dependent on both formulation and cellular context (**Figure 3E**). Overall, DiI-labeled LNPs were generally less affected than DiD- or DiR-labeled LNPs, whereas DiR incorporation was most frequently associated with reduced EGFP expressions. Together, these results indicate that fluorescent lipid labelling is not functionally neutral, both dye identity and dye molar percentage can bias LNP-mediated EGFP expression in a cell type- and formulation-dependent manner.

### Fluorescent lipid labeling reprograms mRNA-LNP expression in zebrafish

The cell-based screen revealed that fluorescent lipid dyes can bias apparent mRNA-LNP activity without detectably altering conventional physicochemical properties. We therefore tested whether this bias persists *in vivo*. Three dye molar percentages for *in vivo* evaluation, 0 mol% as the dye-free control, 0.2 mol% as an intermediate labeling condition and 0.5 mol% as a high-labeling condition. LNPs were injected intravenously into the duct of Cuvier of 3-day post-fertilization AB/TL zebrafish embryos, and whole-body EGFP expression was quantified by confocal microscopy 24 h after injection (**Figure 4A**).

**Figure 4.**
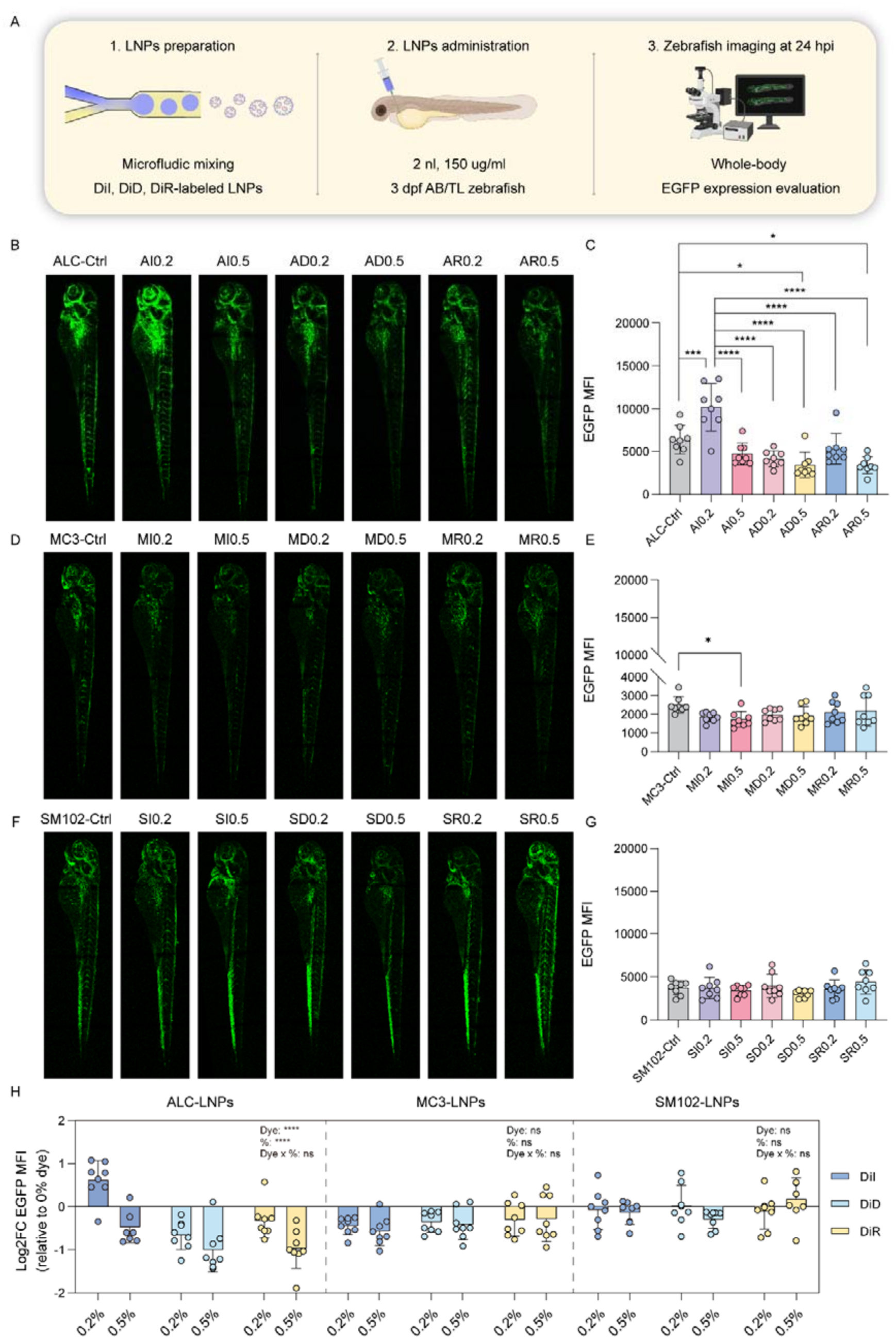
Fluorescent lipid labelling alters mRNA-LNP expression in zebrafish embryos. **(A)** Experimental workflow of mRNA-LNP expression evaluation in zebrafish. EGFP mRNA-LNPs containing DiI, DiD or DiR at 0, 0.2 or 0.5 mol% were prepared by microfluidic mixing and injected into the duct of Cuvier of 3 dpf zebrafish embryos at 2nl per fish using mRNA concentration of 150 µg/mL, and EGFP expression was imaged 24 h post-injection. (**B, D, F**) Representative confocal images of zebrafish embryos treated with ALC-0315-, MC3- or SM-102-based LNPs, respectively. (**C, E, G**) Quantification of whole-body EGFP mean fluorescence intensity (MFI) for ALC-0315-, MC3- and SM-102-based LNPs, respectively. Statistical significance in **C, E** and **G** was determined by one-way ANOVA followed by multiple-comparisons testing. (**H**) Log2 fold-change in EGFP MFI for each labeled formulation relative to the matched dye-free control within the same ionizable lipid background. Statistical significance in **H** was determined by two-way ANOVA followed by Šídák-adjusted post hoc tests; ****P ≤ 0.0001, ***P ≤ 0.001, **P ≤ 0.01, *P ≤ 0.05. Data are presented as mean ± SD (n = 8 zebrafish embryos per group).

The influence of fluorescent lipid labeling was only evident for ALC-based LNPs (**Figure 4B, C**). Incorporation of 0.2 mol% DiI increased EGFP expression relative to the dye-free ALC-Ctrl LNPs, whereas increasing DiI to 0.5 mol% reduced expression. In contrast, DiD- and DiR-labeled ALC-LNPs generally showed reduced EGFP expression relative to ALC-Ctrl, with stronger suppression observed at 0.5 mol% than at 0.2 mol%. These results indicate that the effect of lipid dye incorporation *in vivo* is not uniform but depends on both dye identity and dye molar percentage. MC3-based LNPs produced lower overall EGFP expression than ALC-0315-based LNPs and showed more modest dye-dependent changes (**Figure 4D, E)**. Most dye-labeled MC3 formulations showed EGFP expression close to or slightly below the MC3-Ctrl group, with the clearest reduction observed for MI0.5. SM-102-based LNPs appeared comparatively less sensitive to dye incorporation, with EGFP expression remaining broadly similar across dye identities and dye molar percentages (**Figure 4F, G)**. Together, these findings suggest that the impact of fluorescent lipid labeling on zebrafish EGFP expression is strongly influenced by the ionizable lipid background.

Whole-embryo images suggested that ionizable lipid identity influenced the spatial pattern of EGFP expression. ALC- and MC3-based LNPs showed prominent EGFP expression in the anterior region of zebrafish embryos, with MC3-based LNPs showing overall weaker expression than ALC-based LNPs (**Figure S3, 4**). In contrast, SM-102-based LNPs showed a more pronounced signal in regions anatomically consistent with scavenger endothelial cells (**Figure S5**), which serve a liver sinusoidal endothelial cell-like clearance function in zebrafish.^30–32^ Interestingly, within the SM-102 group, increasing DiI incorporation from 0.2 to 0.5 mol% shifted the EGFP signal from a more diffused whole-body pattern towards a more scavenger endothelial cell-associated pattern, whereas the opposite trend was observed for DiR-labeled SM-102 LNPs.

To directly visualize dye-induced changes relative to matched dye-free controls, EGFP expression was expressed as log2 fold-change for each labeled formulation (**Figure 4H**). This analysis confirmed that ALC-based LNPs were most sensitive to fluorescent lipid incorporation, showing an increase with 0.2 mol% DiI but reduced expression with 0.5 mol% DiI and with DiD or DiR labeling. MC3- and SM-102-based LNPs showed smaller dye-induced shifts, although modest reductions were observed for several labeled formulations.

Overall, these data demonstrate that fluorescent lipid labelling can alter mRNA-LNP expression *in vivo* in a dye identity-, dye molar percentage- and ionizable lipid-dependent manner.

### Dye-dependent changes in LNP morphology and cellular mRNA abundance

Dye-dependent differences in zebrafish EGFP expression were most pronounced for ALC-0315 LNPs. This formulation series was therefore selected for further structural characterization by cryo-TEM. Because LNPs experience progressive acidification during endosomal maturation, particles were imaged at both pH 7.4 and pH 6.0. Three particle morphologies were identified at both pH values: solid core, biphasic split and biphasic dense (**Figure 5A**). At pH 7.4, solid-core particles were the most abundant class in most ALC-0315 LNPs, whereas AR0.2 exhibited an approximately equal distribution among the three morphology classes (**Figure 5B**). Acidification to pH 6.0 shifted the population composition, and the direction of the shift depended on the dye (**Figure 5C**). The biphasic-dense fraction fell in all LNP formulations, including the dye-free control, from 13.9–32.8% at pH 7.4 to 1.3–8.0% at pH 6.0. The largest decreases were observed for the DiR-containing LNPs and AI0.2. The lost biphasic-dense fraction was redistributed differently depending on the dye. In the control and DiR-containing LNPs, it was converted mainly to solid core: AR0.2 rose from 34.3% to 63.0% and AR0.5 from 46.9% to 75.1%, the highest solid-core fraction at pH 6.0. DiI- and DiD-containing LNPs shifted instead towards biphasic split (from 24–31% to 38–51%), and AD0.2 was the only formulation in which biphasic split (51.2%) exceeded solid core (46.8%).

**Figure 5.**
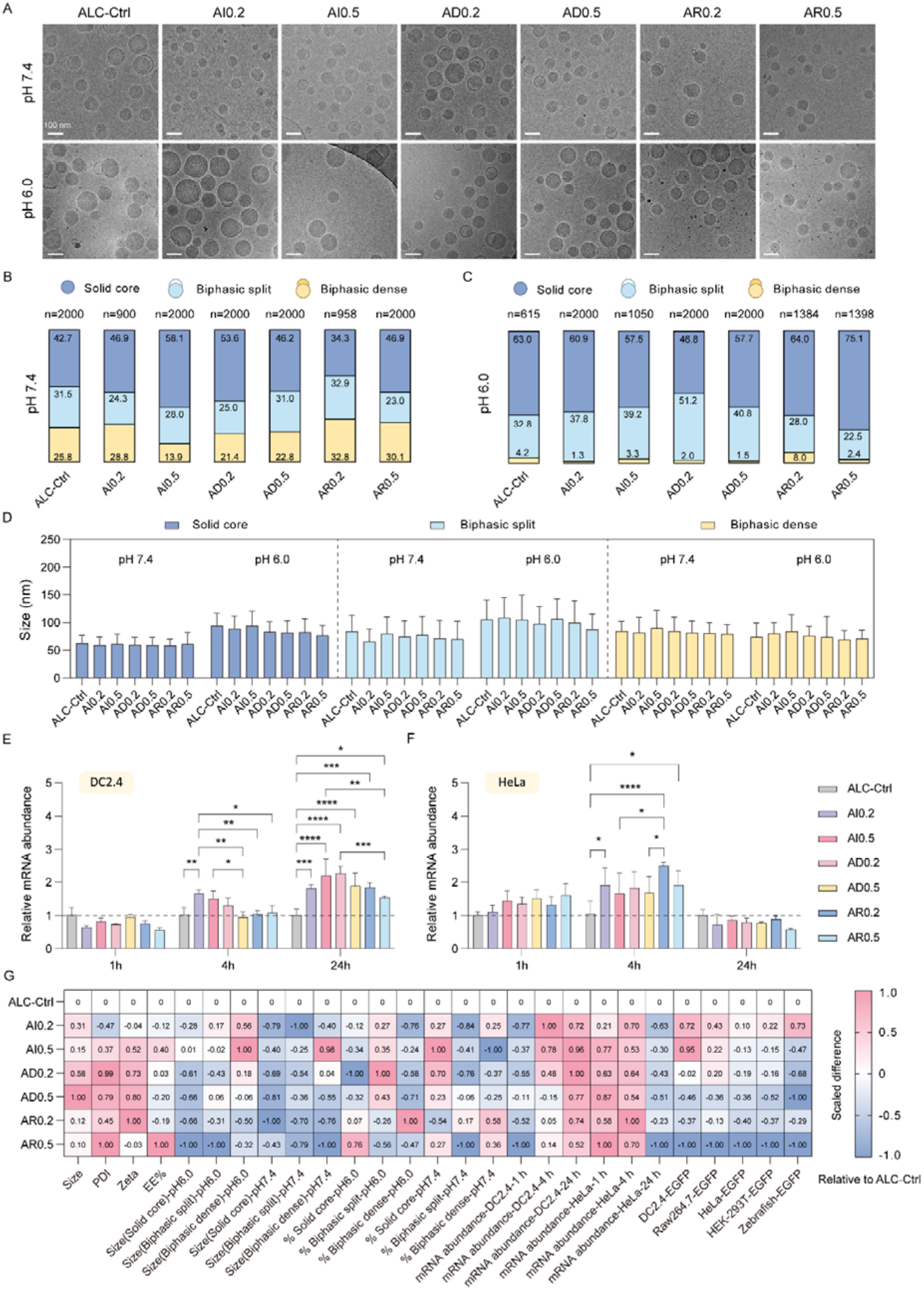
Effects of fluorescent lipid labeling on LNP morphology and cellular mRNA abundance. **(A)** Representative cryo-TEM images of dye-free ALC-0315 LNPs (ALC-Ctrl) and ALC-0315 LNPs containing DiI, DiD or DiR at 0.2 or 0.5 mol%, imaged at pH 7.4 and pH 6.0. Scale bars, 100 nm. (**B, C**) Relative abundance of solid-core, biphasic-split and biphasic-dense particles at pH 7.4 (**B**) and pH 6.0 (**C**). Values within the bars indicate the percentage of classified particles in each morphology class. The *n* above each bar indicates the number of particles included in the morphology analysis for that formulation at the indicated pH. (**D**) Mean particle diameter of each morphology class determined by cryo-TEM at pH 7.4 and 6.0. (**E, F**) Relative EGFP mRNA abundance measured by RT-qPCR in DC2.4 (E) and HeLa (F) cells at 1, 4 and 24 h following LNP treatment. At each time point, mRNA abundance was normalized to the corresponding dye-free ALC-Ctrl group. Data are presented as mean ± SD. Statistical comparisons were performed using two-way ANOVA followed by Tukey’s multiple comparisons test. (**G**) Heatmap summarizing dye-associated changes in conventional physicochemical properties, cryo-TEM-derived morphology metrics, cellular mRNA abundance and EGFP expression relative to ALC-Ctrl. For physicochemical and morphology parameters, differences from ALC-Ctrl were calculated, whereas cellular mRNA abundance and EGFP expression were expressed as log_2_ fold change. Each parameter was subsequently scaled by the maximum absolute change across dye-labeled formulations, resulting in values ranging from −1 to +1. Blue and pink indicate decreases and increases relative to ALC-Ctrl, respectively, while white indicates no change. The color intensity represents the relative magnitude of change within each parameter, rather than its absolute magnitude or statistical significance. ****P ≤ 0.0001, ***P ≤ 0.001, **P ≤ 0.01, *P ≤ 0.05.

In addition to morphology distributions, particle diameters were evaluated separately for each morphology class (**Figure 5D**). At both pH 7.4 and pH 6.0, fluorescent lipid incorporation resulted in relatively small variations in morphology-specific particle diameters, with no pronounced dye-dependent changes observed. In contrast, particle size changed more noticeably with pH, and the direction of these changes depended on the morphology. At pH 6.0, particle diameters were 15–33 nm larger for solid-core particles and 17–42 nm larger for biphasic-split particles, whereas biphasic-dense particles were 2–9 nm smaller than at pH 7.4.

To test whether fluorescent lipid labeling affects cellular mRNA uptake, intracellular EGFP mRNA were quantified by RT-qPCR in DC2.4 and HeLa cells at 1, 4 and 24 h after LNP treatment. At each time point, mRNA abundance was normalized to the corresponding dye-free ALC-Ctrl formulation (**Figure 5E, F**). Distinct time- and cell-type-dependent patterns were observed. In DC2.4 cells, most dye-labeled formulations showed lower mRNA levels at 1 h but higher levels at 4 and 24 h (**Figure 5E**). Interestingly, AD0.2 exhibited higher mean mRNA abundance than AR0.5 at all three time points, with the difference reaching statistical significance at 24 h. At 24 h, AD0.2 and AR0.5 exhibited approximately 2.3-fold and 1.5-fold higher mRNA abundance than ALC-Ctrl. In contrast, HeLa cells generally showed higher relative mRNA abundance at 1 and 4 h, whereas all dye-labeled formulations showed lower mean abundance than the time-matched control at 24 h (**Figure 5F**). To visualize the overall time-dependent changes in mRNA abundance, all measurements were additionally normalized to the ALC-Ctrl group at 1 h within each cell line (**Figure S6A, B**). While mRNA abundance increased over time across all formulations in DC2.4 cells, HeLa cells showed more variable patterns, with further increases at 24 h mainly observed for ALC-Ctrl and AI0.5.

To systematically compare dye-associated changes across the investigated formulations, differences in physicochemical properties, cryo-TEM-derived morphology metrics, cellular mRNA abundance and EGFP expression relative to ALC-Ctrl were summarized in a heatmap (**Figure 5G**). For each parameter, the changes relative to ALC-Ctrl were scaled to the maximum absolute change across the dye-labeled formulations, allowing parameters with different units and ranges to be displayed on a common color scale. Although this normalization highlights the direction and relative magnitude of changes within each parameter, it does not reflect their absolute magnitude or statistical significance. The heatmap showed that dye incorporation generally resulted in slightly larger hydrodynamic diameters and higher PDI values, while zeta potential shifted towards less negative values in most formulations. In contrast, morphology-specific particle diameters generally showed small decreases following dye incorporation. In particular, smaller solid-core and biphasic-dense particle diameters at pH 6.0 tended to coincide with lower EGFP expression across several cell lines. Changes in morphology proportions were more dependent on formulation and pH, without a consistent pattern relative to EGFP expression. Cellular mRNA abundance also showed different patterns relative to EGFP expression, with positive trends at all three time points in DC2.4 cells, but negative trends at 1 and 4 h and a positive trend at 24 h in HeLa cells.

To further evaluate these potential relationships, exploratory Spearman correlation analyses were performed between the measured parameters and EGFP expression across the seven ALC-0315-based formulations (**Figure S6C**). Negative correlations between PDI and EGFP expression were observed in HeLa cells, HEK-293T cells and zebrafish embryos. Among the cryo-TEM-derived parameters, biphasic-dense particle diameter at pH 6.0 showed positive correlations with EGFP expression in DC2.4, HeLa and RAW264.7 cells, while solid-core particle diameter at pH 6.0 was positively correlated with expression across all cell lines. In contrast, none of the morphology proportions showed significant correlations with EGFP expression. Besides, no significant correlations were identified between cellular mRNA abundance at 1, 4 or 24 h and EGFP expression at 24 h in either DC2.4 or HeLa cells. Although several associations reached nominal significance, none of the previously evaluated correlations remained significant after multiple-testing correction (**Table S8**). Together, these findings demonstrate that fluorescent lipid labeling can alter LNP structural properties and cellular mRNA abundance. However, no single measured parameter consistently accounted for the dye-dependent differences in EGFP expression across the investigated biological models.

### Fluorescent lipid labeling alters FLuc-LNP expression and relative tissue fluorescence profiles in mice

To investigate whether the dye-dependent effects observed in cultured cells and zebrafish embryos also occur in mice, ALC-0315-based LNPs containing 0, 0.2, or 0.5 mol% of DiI, DiD, or DiR were selected for further evaluation. For these experiments, EGFP mRNA was replaced with firefly luciferase (Fluc) mRNA while the formulation composition and preparation procedure were kept unchanged. The resulting Fluc mRNA-LNPs showed comparable hydrodynamic diameter, PDI, zeta potential, and mRNA encapsulation efficiency across formulations, consistent with the physicochemical profiles previously observed for EGFP mRNA-LNPs (**Figure 6A–C**). To assess whether the dye-dependent expression patterns were maintained following cargo replacement, Fluc mRNA-LNPs were evaluated in DC2.4 and HeLa cells. Interestingly, DiI-labeled LNPs showed different expression patterns between the two reporter systems. In DC2.4 cells, DiI incorporation had previously increased EGFP expression, whereas both AI0.2 and AI0.5 showed lower relative luciferase activity. Similarly, in HeLa cells, DiI incorporation had little effect on EGFP expression but resulted in lower luciferase activity (**Figure S7A, B**). In contrast, the trends towards reduced expression observed with DiD- and DiR-labeled LNPs were largely maintained, with the lowest luciferase activity observed for AD0.5 in DC2.4 cells and AR0.5 in HeLa cells.

**Figure 6.**
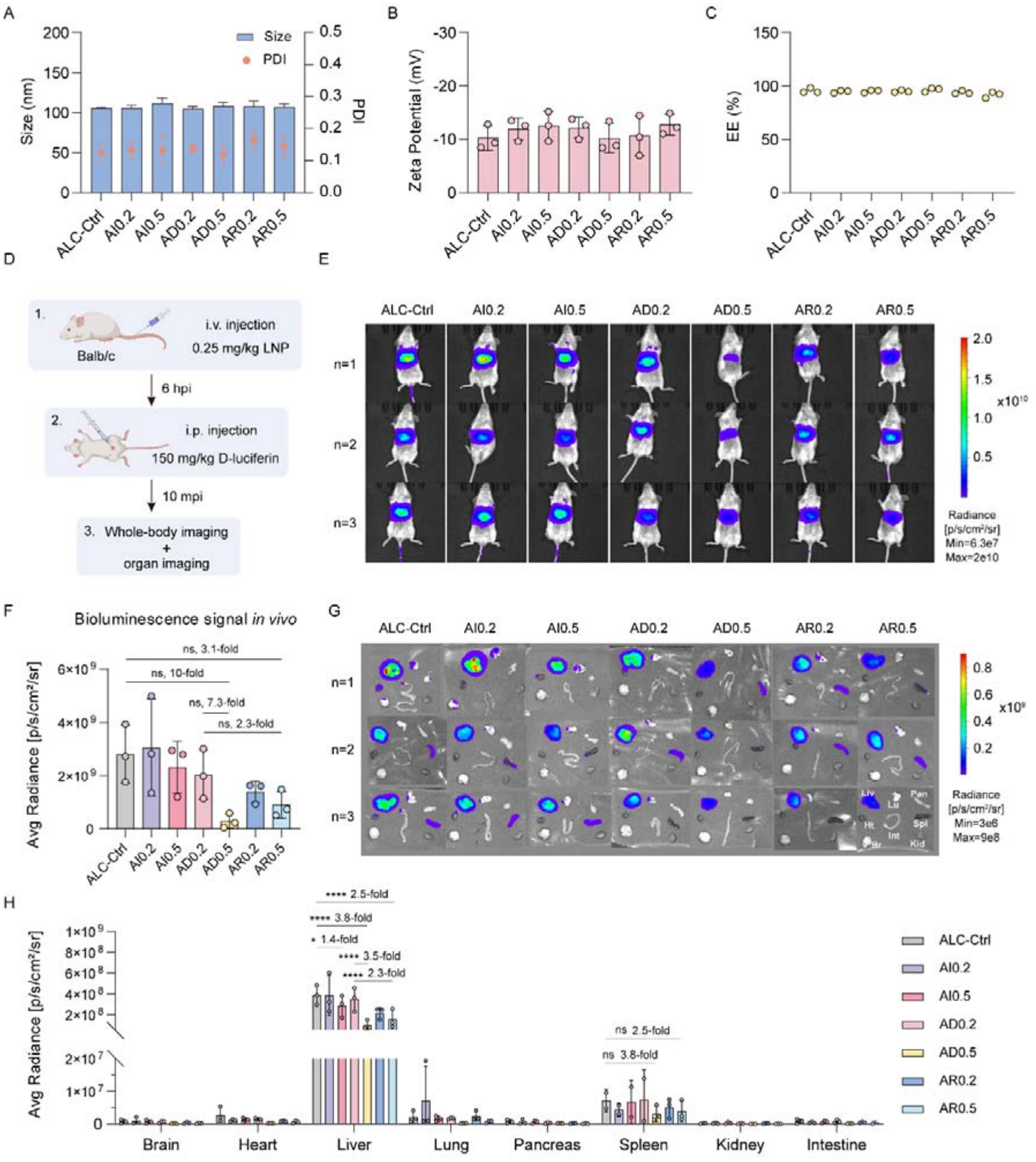
Effects of fluorescent lipid labeling on mRNA-LNP-mediated luciferase expression in mice. **(A–C)** Physicochemical characterization of ALC-0315-based LNPs encapsulating firefly luciferase (Fluc) mRNA: hydrodynamic diameter and polydispersity index (PDI) (**A**), zeta potential (**B**), and mRNA encapsulation efficiency (**C**). (**D**) Schematic of the *in vivo* experiment. BALB/c mice were injected intravenously with Fluc mRNA-LNPs (0.25 mg/kg mRNA). At 6 h post-injection, D-luciferin (150 mg/kg) was administered intraperitoneally, and whole-body bioluminescence was imaged 10 min later, followed by *ex vivo* imaging of collected organs. (**E**) Whole-body bioluminescence images of mice treated with the seven LNP formulations. (**F**) Quantification of whole-body bioluminescence (average radiance, photons/s/cm^2^/sr). (**G**) *Ex vivo* bioluminescence images of organs from individual mice. (**H**) Quantification of ex vivo bioluminescence in the brain, heart, liver, lung, pancreas, spleen, kidney, and intestine (average radiance, photons/s/cm^2^/sr). Data are presented as mean ± SD (n = 2 or 3 mice per group); each point represents one mouse. Statistical analysis was performed by one-way ANOVA with Tukey’s multiple comparisons test for (**F**) and two-way ANOVA with Šídák’s multiple-comparisons test for (**H**). Fold changes relative to ALC-Ctrl are indicated above the corresponding bars. ns, not significant; ****P ≤ 0.0001, ***P ≤ 0.001, **P ≤ 0.01, *P ≤ 0.05

The LNPs were subsequently administered intravenously at an mRNA dose of 0.25 mg/kg, and whole-body bioluminescence was measured 6 h after injection, followed by ex vivo imaging of the collected tissue samples (**Figure 6D**). Consistent with the trends observed in zebrafish embryos, fluorescent lipid incorporation tended to alter whole-body Fluc expression in a dye- and concentration-dependent manner (**Figure 6E, F**). Relative to dye-free ALC-Ctrl LNPs, 0.2 mol% DiI slightly increased the mean bioluminescence signal, whereas 0.5 mol% DiI reduced it. DiD- and DiR-labeled LNPs generally produced lower signals than ALC-Ctrl, with greater reductions at 0.5 mol% than at 0.2 mol%. The strongest reduction was observed for AD0.5 (approximately 10-fold lower mean signal than ALC-Ctrl), followed by AR0.5 (3.1-fold lower). However, none of these differences reached statistical significance.

*Ex vivo* bioluminescence imaging revealed that the liver was the predominant site of Fluc expression following intravenous administration, whereas substantially lower signals were detected in the spleen and other collected organs, including the brain, heart, lungs, pancreas, kidneys, and intestine (**Figure 6G, H**). Dye-dependent differences were most evident in the liver, where higher dye loading generally resulted in lower bioluminescence, and AD0.5 exhibited the lowest mean hepatic signal. In addition to functional mRNA expression, the influence of dye incorporation on the relative organ fluorescence distribution was also examined. However, substantial interference from Fluc bioluminescence was observed in the DiI and DiD detection channels, preventing reliable quantification of their fluorescence signals. Therefore, the organ fluorescence analysis was restricted to DiR-labeled LNPs, for which interference was negligible under the imaging conditions used (**Figure S7C**). Both AR0.2 and AR0.5 showed the highest relative fluorescence contribution from liver samples, followed by spleen. Increasing DiR incorporation from 0.2 to 0.5 mol% was associated with a lower relative fluorescence contribution from the liver and a higher contribution from the spleen (**Figure S7D**).

Collectively, these *in vivo* results indicate that fluorescent lipid labeling can influence LNP-mediated Fluc-mRNA expression, although the magnitude and direction of the observed changes may vary between reporter systems. In addition, the shift in relative organ fluorescence between AR0.2 and AR0.5 suggests that dye loading may also alter the tissue distribution patterns obtained by fluorescence-based tracking. In mice, dye-dependent differences in Fluc expression were observed, particularly in the liver. Furthermore, increasing DiR incorporation from 0.2 to 0.5 mol% was accompanied by changes in the relative tissue fluorescence distribution, with a lower fluorescence contribution from liver samples and a higher contribution from spleen samples. Together, these findings highlight that fluorescent lipid labeling can affect functional mRNA expression and alter the tissue fluorescence patterns observed using fluorescence-based tracking.

## Discussion

This study shows that fluorescent lipid dyes can alter mRNA-LNP activity in ways that are not captured by standard physicochemical characterization. Across a 39-formulation library, incorporation of DiI, DiD or DiR up to 0.5 mol% did not substantially change particle size, polydispersity, surface potential or mRNA encapsulation efficiency. Nevertheless, dye-labeled formulations produced clear changes in EGFP and luciferase expression across different cell types and ionizable lipid backgrounds. These effects were dye-, dose-, and formulation-dependent, with DiI generally showing weaker effects relative to dye-free controls, whereas DiD and DiR, particularly at 0.5 mol%, more frequently reduced protein expression. Dye-dependent differences were also observed in LNP morphology and structural responses to acidification. *In vivo* experiments further revealed changes in protein expression in zebrafish embryos, with similar trends in mice. Together, these findings indicate that fluorescent lipid dyes can act as functional formulation variables rather than purely passive labels.

These findings are particularly relevant to current LNP researches, in which fluorescent lipid dyes are widely used to study cellular uptake, intracellular localization, and *in vivo* biodistribution.^33–39^ In such experiments, fluorescence-based readouts are often used to report specific aspects of LNP behavior, while the functional impact of the labeling step itself is not always evaluated in parallel. Our literature survey supports this concern by showing substantial variation in dye identity and dye molar percentage across nucleic acid-loaded LNP studies, as well as frequent changes in labeling strategy between cell-based and animal experiments. While such variation is technically understandable because different assays impose different optical requirements. However, our results demonstrate that changing the dye identity or dye molar percentage can also change the biological performance of the formulation. Consequently, when different labeling conditions are used across experiments, differences in LNP behavior may arise not only from the biological models or experimental conditions but also from differences in the labeling strategy itself.

The different effects observed for DiI, DiD and DiR raise the question of how fluorescent lipid dyes influence functional mRNA delivery. Although these dyes share two C18 alkyl chains, they differ in the length of their conjugated polymethine bridge, which may influence their interactions with surrounding lipid molecules. Small compositional changes may alter LNP outer shell, particle architecture, or protein corona formation after exposure to biological fluids.^40–44^ Given that successful mRNA delivery is ultimately governed by a cascade of biological processes, including endocytic uptake, endosomal trafficking, endosomal escape, cytosolic mRNA release, and subsequent translation, ^9,45–47^ dye incorporation may affect one or more of these processes, ultimately leading to differences in protein expression.

The discrepancy between comparable conventional physicochemical properties and altered protein expression prompted us to investigate LNP internal morphology. Cryo-TEM analysis revealed that dye incorporation influenced both LNP morphology and its response to acidification. These structural differences may be relevant to intracellular processing, given the progressive acidification during endosomal trafficking. However, none of the correlations between the measured structural parameters and EGFP expression remained statistically significant after correction for multiple comparisons. Notably, AI0.2 and AR0.5 exhibited comparable solid-core populations at pH 7.4 but distinct expression outcomes, suggesting that morphology classification alone may not capture the structural features relevant to functional mRNA delivery. Although the limited number of formulations restricts our ability to establish structure–activity relationships, complementary techniques such as small-angle X-ray scattering (SAXS) could provide further insights into internal lipid–RNA organization and pH-dependent structural changes.

Several limitations should be acknowledged. We focused on three commonly used carbocyanine dyes and three ionizable lipids, and other fluorescent labeling strategies may produce different effects. Furthermore, structural characterization and mammalian experiments were restricted to ALC-0315-based LNPs. The mouse experiments also included a limited number of animals and were performed at a single time point. In addition, cryo-TEM characterized LNP morphology at two distinct pH values but did not directly resolve molecular lipid organization or dynamic structural changes during intracellular trafficking. Further investigation of dye localization, lipid packing, protein corona formation, and productive cytosolic mRNA delivery would help clarify the mechanisms underlying dye-dependent changes in protein expression.

From a practical perspective, fluorescent lipid labeling should be considered as part of LNP formulation design rather than as a purely optical modification. Whenever technically feasible, the same dye identity and dye molar percentage should be maintained across experimental settings. Importantly, comparable conventional physicochemical properties should not be considered sufficient evidence of functional equivalence between dye-labeled and dye-free LNPs. Functional validation against matched dye-free formulations is therefore essential. Orthogonal methods, including mass spectrometry-based lipid quantification, direct RNA quantification, bioluminescent reporter systems, or radiolabeling-based biodistribution approaches, could help distinguish dye fate, lipid fate, RNA persistence, intact LNP distribution, and productive mRNA translation.^48^

In conclusion, fluorescent lipid dyes are powerful tools for visualizing LNPs, but they are not necessarily functionally innocent. Dye identity and dye molar percentage can affect mRNA-LNP expression *in vitro* and *in vivo* despite preserved conventional physicochemical properties. This does not argue against fluorescent labeling, rather, it calls for more careful use. Transparent reporting, optimization of dye loading, functional comparison with matched dye-free formulations, and orthogonal validation where possible will improve the reliability of LNP tracking studies and reduce potential confounding when fluorescence-based readouts are compared across experimental settings.

## Materials and Methods

### Reagents

DLin-MC3-DMA, SM-102, ALC-0315, cholesterol, 1,2-distearoyl-sn-glycero-3-phosphocholine (DSPC), and 1,2-dimyristoyl-sn-glycero-3-phosphoethanolamine-N-methoxy(polyethylene glycol)-2000 (DMG-PEG2000) were purchased from Avanti Polar Lipids (distributed through Merck). 1,1′-Dioctadecyl-3,3,3′,3′-tetramethylindodicarbocyanine (DiD) and 1,1′-dioctadecyl-3,3,3′,3′-tetramethylindocarbocyanine perchlorate (DiI) were purchased from Thermo Fisher Scientific. 1,1′-Dioctadecyl-3,3,3′,3′-tetramethylindotricarbocyanine iodide (DiR) was purchased from Lumiprobe. CleanCap® EGFP mRNA (5moU) was purchased from TriLink Biotechnologies (distributed through Tebu-Bio, Boechout, Belgium). The Quant-iT™ RiboGreen™ RNA Assay Kit and Slide-A-Lyzer™ dialysis cassettes (20 kDa MWCO, 0.5 mL) were purchased from Thermo Fisher Scientific (Bleiswijk, The Netherlands). RPMI 1640 medium and Dulbecco’s modified Eagle medium (DMEM) were purchased from Lonza (Verviers, Belgium). Unless otherwise stated, all other reagents were obtained from Sigma-Aldrich.

### Literature search and descriptive analysis

A systematic literature search and descriptive analysis were conducted to evaluate the fluorescent lipid dyes and dye molar percentages used in nucleic acid-loaded lipid nanoparticle (LNP) studies. PubMed was searched for articles published between 1 January 2023 and 31 December 2024 using the following search strategy: (“lipid nanoparticles”[Title/Abstract] OR “LNPs”[Title/Abstract] OR “LNP”[Title/Abstract]) AND 2023/01/01:2024/12/31[Date - Publication] NOT review.

Titles and abstracts were screened first, followed by full-text assessment of potentially eligible studies. Studies were included if they investigated conventional LNP formulations for nucleic acid delivery and used a fluorescent lipid dye LNP labeling, tracking or imaging. Studies were excluded if they were review articles, did not investigate LNPs, did not involve nucleic acid cargo, used dye-labeled cargo rather than lipid dye labelling, did not include dye labelling, or were protocols, commentaries, computational studies, fluorescent payload studies or retracted articles. Eligible manuscripts were included in the final descriptive analysis. Extracted variables included experimental setting, lipid dye identity and dye molar percentage. Experimental setting was classified as cell-based or animal-based. For each setting, dye use was recorded as a dye-use record. A single manuscript could therefore contribute more than one dye-use record if it reported multiple dyes, multiple labeling strategies or both cell-based and animal-based experiments. Dye molar percentage was recorded as reported in the original manuscript. If no dye amount was provided, the record was classified as unspecified.

To assess whether dye-labelling strategies were conserved between *in vitro* and in vivo experiments, a transition analysis was performed using only manuscripts that reported both cell-based and animal-based experiments. Paired records were generated by comparing the dye identity and dye molar percentage used in the cell-based experiment with those used in the corresponding animal experiment. Paired records were classified as unchanged when the same dye identity or dye molar percentage was used in both settings, and as changed when either variable differed between settings. Records with missing dye identity or dye molar percentage were retained and classified as unspecified where applicable.

### Preparation of EGFP and Luciferase mRNA-LNPs

EGFP and Luciferase mRNA-loaded LNPs were prepared by rapid mixing using a T-junction mixer as previously described.^49^ Briefly, mRNA was dissolved in 50 mM sodium citrate buffer (pH 4.0), and lipids were dissolved in absolute ethanol. For dye-labeled formulations, DiI, DiD, or DiR were added to the ethanolic lipid phase at the desired dye molar fraction. The aqueous and ethanolic phases were delivered by syringe pumps into the T-junction mixer and combined at an aqueous: ethanol volumetric ratio of 3:1 to yield a final N/P ratio of 6 (ionizable lipid amines: nucleic acid phosphates). The resulting LNP suspensions were dialyzed overnight against 1× PBS (pH 7.4) to remove residual ethanol.

All formulations were prepared using the same base lipid composition of ionizable lipid, cholesterol, DSPC and DMG-PEG2000 at a molar ratio of 50:38.5:10:1.5. Fluorescent lipid dyes were incorporated at 0, 0.1, 0.2, 0.3 or 0.5 mol% relative to total lipid. For dye-containing formulations, the molar fractions of the base lipids were adjusted proportionally to maintain a total lipid content of 100 mol%. As a representative example, ALC-0315 LNPs containing 0.5 mol% DiD (AD0.5) were prepared using a final molar composition of ALC-0315, cholesterol, DSPC, DMG-PEG_2000_ and DiD of 49.75:38.31:9.95:1.49:0.5. After dialysis, LNPs were concentrated using 100 kDa molecular weight cut-off Amicon Ultra centrifugal filters at 2000 × g.

### Characterization of mRNA-LNPs

Hydrodynamic diameter and polydispersity index (PDI) were measured by dynamic light scattering (Zetasizer Nano S, Malvern Instruments) at 25 °C after dilution of LNPs in 1× PBS (pH 7.4). Zeta potential was determined by electrophoretic mobility (Zetasizer Nano ZS, Malvern Instruments) using folded capillary cells (DTS1070) after dilution of LNPs in 0.1× PBS (pH 7.4). mRNA concentration and encapsulation efficiency were quantified with the Quant-iT™ RiboGreen™ RNA assay. LNPs were diluted in 1× TE buffer with or without Triton X-100 (to disrupt particles). RiboGreen reagent (diluted in 1× TE buffer) was added and fluorescence (λex = 485 nm, λem = 530 nm) was measured on a Spark® microplate reader (TECAN, Männedorf, Switzerland) using an mRNA standard curve. Encapsulation efficiency (EE) was calculated as: EE (%) = [(total mRNA − free mRNA)/total mRNA] × 100.

### *In vitro* mRNA transfection and EGFP expression analysis

DC2.4 (1.5 × 10^4^ cells/well), RAW264.7 (1.5 × 10^4^ cells/well), HeLa (1.2 × 10^4^ cells/well) and HEK-293T (2.0 × 10^4^ cells/well) cells were seeded in 96-well plates and cultured for 24 h at 37 °C. Cells were then treated with EGFP mRNA-LNPs at an mRNA concentration of 250 ng/mL in complete medium and incubated for 24 h at 37 °C in 5% CO_2_. Then, cells were washed with PBS, resuspended in FACS buffer (PBS supplemented with 2% FBS, 0.1% sodium azide, 1 mM EDTA), and analyzed by flow cytometry (CytoFLEX S, Beckman Coulter).

EGFP fluorescence and lipid dye fluorescence were analysed using FlowJo v10 (Tree Star Inc., OR, USA). EGFP mean fluorescence intensity (MFI) was background-subtracted using untreated cells from the same cell line. For visualization and comparison across experimental batches, background-corrected EGFP MFI values were normalized to the matched dye-free formulation within the same ionizable lipid background and cell line. Data were expressed as normalized EGFP MFI and log2 fold-change relative to the corresponding dye-free control. All LNP preparations and mRNA-handling steps were performed using nuclease-free consumables.

### *In vivo* mRNA translation in zebrafish embryos

mRNA translation studies were conducted on wild-type AB/TL zebrafish embryos (Danio rerio). Zebrafish were, in compliance with the directives of the local animal welfare committee of Leiden University, handled and maintained according to Zebrafish Model Organism Database guidelines (http://zfin.org, 2023). Natural spawning at beginning of light period was used for fertilized egg collection, which were subsequently grown at 28.5 °C in egg water (60 µg/mL Instant Ocean Sea salts). At 3 days post-fertilization (dpf), zebrafish embryos were anesthetized and positioned laterally on a 2% (w/v) agarose injection plate. Microinjections were performed under a stereomicroscope using a pulled glass capillary needle controlled by a micromanipulator. Formulations were injected into the Duct of Cuvier at 3 dpf stage with an injection volume of 2 nL containing 150 µg/mL mRNA per embryo. Successful injections were defined by visible liposome fluorescence within the vasculature and the absence of erythrocyte backflow or yolk damage. From the group of correctly injected embryos, eight embryos were randomly selected for further analysis. At 24 h post-injection, lateral z-stack images of zebrafish embryos were acquired using a Leica TCS SP8 confocal microscope. Imaging settings, including laser intensity, detector gain, and offset, were kept constant across all groups to allow unbiased comparison of fluorescence intensity. Images were processed and analyzed using ImageJ software. Corrected mean fluorescence intensity (CMFI) was calculated according to the following formula:

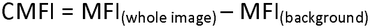

For background correction, three regions of interest (ROIs) were drawn outside the zebrafish embryo. The mean fluorescence intensity of these three ROIs was averaged to obtain the final background MFI used for CMFI calculation.

### RT-qPCR for EGFP-mRNA cellular uptake

DC2.4 and Hela cells were seeded in 6-well plates and cultured for 24 h at 37 °C at the density of 3.0 × 10^5^ cells/well for 24 h treatment group and 5.0 × 10^5^ cells/well for 1 h and 4 h treatment groups. Cells were then treated with EGFP mRNA-LNPs at an mRNA concentration of 250 ng/mL in complete medium and incubated for 1h, 4h and 24 h at 37 °C in 5% CO_2_. Then, the total RNA was isolated according to the manufacturer’s instructions (Monarch Spin RNA Isolation Kit (Mini) (NEB #T2110)). Briefly, cells were washed 3 times with pre-warmed PBS and lysed with the 700 µl supplied lysis buffer. RNA purification was performed through the RNA binding, washing and elution steps according to the manufacture’s protocol. The concentration of extracted RNA was determined by measuring absorbance at 260 nm using a NanoDrop spectrophotometer. Then, the RNA was diluted (final concentration 1 µg) and mixed with RT-qPCR regents (Luna® Universal One-Step RT-qPCR Kit (E3005)). The relative expression levels of EGFP were determined using the comparative CT (ΔΔCT) method, with β-actin serving as the reference gene.

### *In vitro* luciferase expression

Luciferase mRNA-LNPs (Luc mRNA-LNPs) are prepared as described above. DC2.4 (1.5 × 10^4^ cells/well) and HeLa (1.2 × 10^4^ cells/well) cells were seeded in 96-well plates and cultured for 24 h at 37 °C. Cells were then treated with Luc mRNA-LNPs at an mRNA concentration of 250 ng/mL in complete medium and incubated for 24 h at 37 °C in 5% CO_2_. Luciferase expression was measured using the Promega Luciferase Assay System (Catalogue number E1500, Promega) according to the manufacturer’s protocol. Briefly, cells were washed with pre-warmed PBS and lysed with the supplied lysis reagent. Then the luciferase activity was measured using a luminometer with a 2s delay between the injection of Luciferase Assay Reagent and measurement, followed by 10s integration time.

### Cryo-electron microscopy and particle morphology analysis

Following preparation as described above, the LNP dispersions were concentrated to a total lipid concentration of approximately 25 mM. Samples for imaging at pH 7.4 were maintained in PBS. For imaging at pH 6.0, the pH of the concentrated LNP dispersions was adjusted to 6.0 by adding 50 mM citrate buffer (pH 4.0). Seven ALC-0315 LNP formulations were examined by cryogenic transmission electron microscopy (cryo-TEM) at ATEM Structural Discovery (Remscheid, Germany). A 4 µL aliquot of each sample was applied to a holey carbon copper grid and incubated for 1 min at 4 °C and 100% relative humidity. Excess liquid was blotted away, and the grids were immediately vitrified by plunge-freezing in liquid ethane at −180 °C. The vitrified grids were stored under liquid nitrogen until imaging.

Images were acquired on a 200 kV transmission electron microscope equipped with a direct electron detector. A low-magnification overview (150×) of each grid was used to identify regions with an estimated ice thickness of 200–300 nm. Micrographs were acquired at approximately 45,000× under low-dose conditions, with 10 frames recorded per exposure. Frames were aligned to correct for beam-induced motion and summed for analysis.

Particles were identified and classified as solid core, biphasic split or biphasic dense using ATEM’s machine-learning workflow. Between 600 and 2,000 particles were evaluated per formulation at each pH. The relative abundance of each class was expressed as a percentage of all classified particles. The projected-area diameter was defined as the diameter of a circle with the same projected area as the particle. Mean particle size was calculated separately for each morphology class, formulation and pH.

### Ethical approval

Mice experiments carried out in this study received approval from the Animal Ethics Committee of the French Ministry, under the agreement number APAFIS #42518, and were conducted in accordance with the guidelines of the Institutional Animal Care and Use Committee of Grenoble Alpes University (French equivalents of IACUC). The experiments were conducted at the Small Animal Imaging Platform Optimal (V. Josserand), IAB Grenoble.

### *In vivo* imaging fluorescence and bioluminescence

Female BALB/c mice (6-week-old) from Janvier Laboratories (Le Genest-Saint Isle, France) were used in the study. The fur of the mice was shaved before imaging to minimize light absorption and scattering. Fluc mRNA-LNPs were injected intravenously via the caudal vein at an mRNA dose of 0.25 mg/kg in a volume of 200 µl. At 6 h post-injection, conscious mice received an intraperitoneal injection of D-luciferin (150 mg/kg). Five minutes later, mice were anesthetized with isoflurane for an additional 5 min before imaging. Mice were placed in the supine position in an IVIS Kinetic imaging system (PerkinElmer, Villebon-sur-Yvette, France).

Whole-body bioluminescence imaging (BLI) was performed using automatic exposure, F/stop 1 and binning 8 settings. Fluorescence imaging was performed using excitation/emission filters adapted to each dye: 540/620 ± 20 nm for DiI, 620/670 ± 20 nm for DiD, and 740/790 ± 20 nm for DiR. A binning of 2 was used with F/stop 1, and fluorescence was recorded for 1 and 5 seconds. Following whole-body imaging, mice were euthanized, and tissue samples from the brain, heart, liver, lungs, pancreas, spleen, kidneys, and intestine were collected for *ex vivo* BLI and fluorescence imaging.

Semiquantitative data were obtained using the Wasabi® software (Hamamatsu, Massy, France) by drawing regions of interest (ROIs) on the different organs and background. Results of BLI were expressed as average radiance [p/s/cm^2^/sr] Fluorescence signals were expressed as the average radiant efficiency in [p/s/cm^2^/sr] / [µW/cm^2^]. The background signal was removed in all conditions. Background signals were subtracted before further analysis. Due to interference from Fluc bioluminescence in the DiI and DiD detection channels, quantitative organ fluorescence analysis was restricted to DiR-labeled LNPs. For each mouse, the background-corrected average radiant efficiency of each collected tissue sample was normalized to the sum of the corresponding values across all collected samples from the same mouse and expressed as a percentage. Relative fluorescence distributions were compared between LNPs containing 0.2 and 0.5 mol% DiR.

### Statistical analysis

Data are presented as mean ± S.D. Statistical analyses were performed in GraphPad Prism (v9.5.1). One-way ANOVA and Two-way ANOVA with Šídák’s multiple comparisons test were applied as indicated. For the log2FC plots, statistical testing was performed on the log2FC values using only dye-labeled groups (excluding the 0% dye control, which by definition equals 0 after normalization). For post hoc pairwise-comparison plots and tables, testing was performed on the normalized EGFP MFI dataset including the 0% dye control, enabling direct comparisons of 0% vs 0.2%, 0% vs 0.5%, and 0.2% vs 0.5% within each dye, as well as dye-to-dye comparisons at fixed molar fraction. ****P ≤ 0.0001, ***P ≤ 0.001, **P ≤ 0.01, *P ≤ 0.05.

## Author contributions

Y.Z. and A.K. conceived and designed the study. Y.Z. and S.Z. conducted the literature survey, prepared and characterized the LNP formulations, performed in vitro experiments, and analyzed the data. S.Z. performed the physicochemical characterization of FLuc mRNA-LNPs and evaluated FLuc expression in vitro. Y.Z. conducted the zebrafish experiments and analyzed the corresponding data. O.E.R. contributed to data interpretation and the preparation of EGFP mRNA-LNPs for physicochemical characterization. D.A. contributed to data interpretation and coordinated sample shipment for cryo-TEM analysis. K.B., I.T., and G.B. performed cryo-TEM imaging and particle morphology analysis. L.S. designed the mouse experiments and contributed to data analysis and interpretation. Y.Z. prepared the final figures and wrote the original draft of the manuscript. A.K. and L.S. supervised the research. All authors reviewed and approved the final manuscript.

## Acknowledgements

Y.Z and S.Z contributed equally to this work and gratefully acknowledges the China Scholarship Council (CSC). The authors thank Melanie Zorron (ATEM Structural Discovery) and Dr. Panagiota Papadopoulou (Institute of Chemical Biology, National Hellenic Research Foundation, Athens, Greece) for her constructive feedback on cryo-TEM data analysis. The French Research National Agency (ANR) via project “LADY” ANR-25-CE44-3914 is gratefully acknowledged. The optimal small animal imaging platform is supported by France Life Imaging (French program “Investissement d’Avenir” grant; “Infrastructure d’avenir en Biologie Sant.”, ANR-11-INBS-0006).

