## Supplementary material for "When color matters: Fluorescent lipid dyes modulate the structure and function of mRNA lipid nanoparticles": SI

*Correspondence:

E-mail: lucie.sancey@univ-grenoble-alpes.fr; a.kros@chem.leidenuniv.nl

### Supporting Figures and Tables

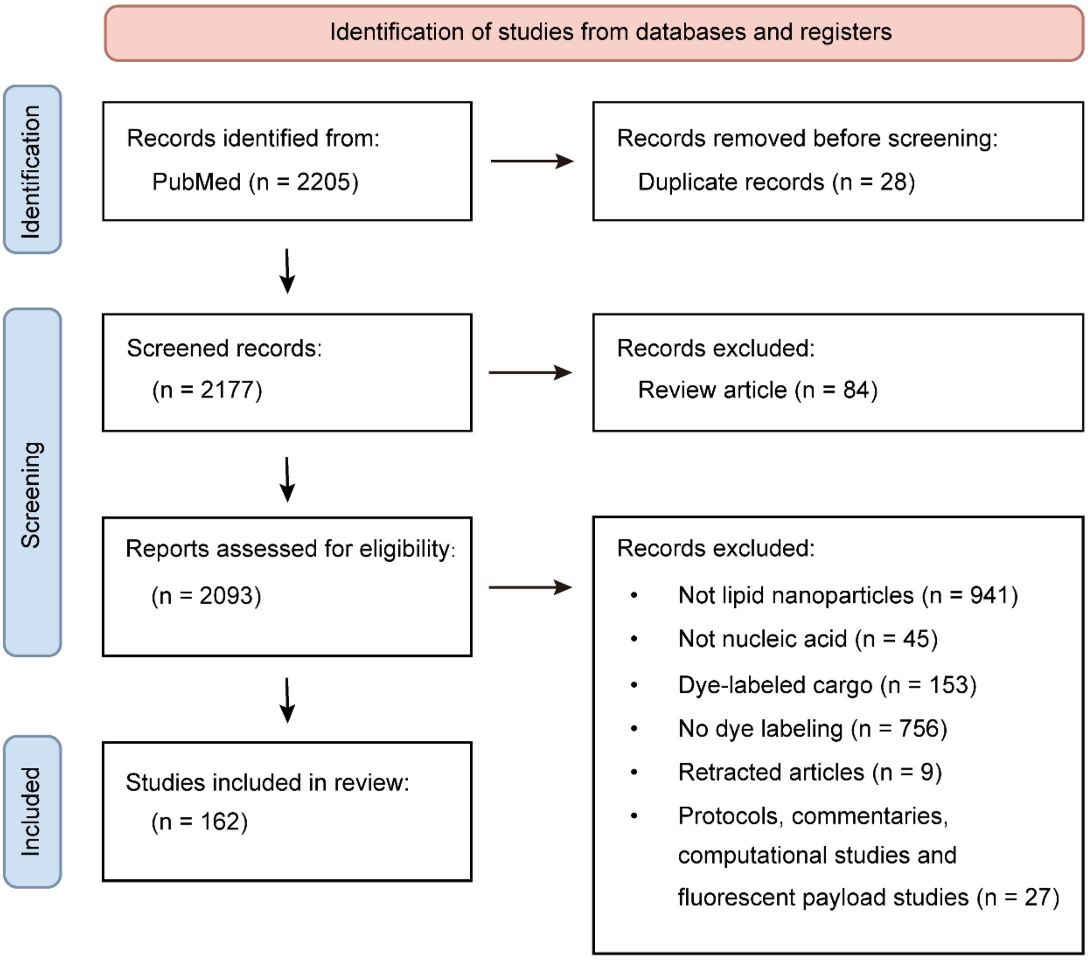


**Figure S1. PRISMA flow diagram of the literature search and selection process.** Records identified from PubMed were screened according to predefined eligibility criteria. The numbers of records excluded at each stage and the corresponding reasons for exclusion are shown.

**Table S1. Transition in lipid dye identity from cell to animal studies.** Summary of lipid dye categories used in cell studies and the corresponding dye categories used in animal studies within the same manuscripts. Each entry represents a paired cell–animal dye-use record. Percentages were calculated using the total number of paired dye-use records as the denominator (n = 144).

| Cell study | Animal study | Number of paired records | Percentage, % |
| --- | --- | --- | --- |
| Cy-lipid | No dye used | 4 | 2.78 |
| Cy-lipid | Cy-lipid | 4 | 2.78 |
| DiD | DiI | 1 | 0.69 |
| DiD | DiR | 7 | 4.86 |
| DiD | No dye used | 8 | 5.56 |
| DiD | Other | 1 | 0.69 |
| DiD | DiD | 10 | 6.94 |
| DiI | DiD | 5 | 3.47 |
| DiI | DiR | 4 | 2.78 |
| DiI | Cy-lipid | 1 | 0.69 |
| DiI | No dye used | 6 | 4.17 |
| DiI | Rhodamine-lipid | 1 | 0.69 |
| DiI | DiI | 2 | 1.39 |
| DiO | DiD | 5 | 3.47 |
| DiO | DiR | 4 | 2.78 |
| DiO | Other | 1 | 0.69 |
| DiO | DiO | 1 | 0.69 |
| DiR | Rhodamine-lipid | 1 | 0.69 |
| DiR | DiR | 8 | 5.56 |
| No lipid dye used | Cy-lipid | 4 | 2.78 |
| No lipid dye used | DiO | 1 | 0.69 |
| No lipid dye used | DiD | 9 | 6.25 |
| No lipid dye used | DiI | 4 | 2.78 |
| No lipid dye used | DiR | 18 | 12.50 |
| No lipid dye used | Other | 4 | 2.78 |
| Other | DiD | 4 | 2.78 |
| Other | DiR | 9 | 6.25 |
| Other | DiI | 2 | 1.39 |
| Other | DiI | 2 | 1.39 |
| Other | Other | 3 | 2.08 |
| Rhodamine-lipid | Cy-lipid | 1 | 0.69 |
| Rhodamine-lipid | DiR | 2 | 1.39 |
| Rhodamine-lipid | No dye used | 4 | 2.78 |
| Rhodamine-lipid | Rhodamine-lipid | 3 | 2.08 |
| PE-TopFluor/AF594 | PE-TopFluor/AF594 | 1 | 0.69 |
| **Total** | | **144** | **100** |

**Table S2. Transition in lipid dye loading from cell to animal studies.** The table shows how the reported lipid dye loading changed when studies moved from cell experiments to animal studies within the same manuscripts. Each entry represents a paired cell–animal dye-use record. Percentages were calculated using the total number of paired dye-use records as the denominator (n = 144). “Dose/conc. reported” indicates records where dye amount was reported as concentration or dose rather than mol%.

| Cell study | Animal study | Number of paired records | Percentage, % |
|---|---|---|---|
| 0 mol% | 0.1 mol% | 3 | 2.08 |
| 0 mol% | 0.2 mol% | 2 | 1.39 |
| 0 mol% | 0.5 mol% | 3 | 2.08 |
| 0 mol% | 1 mol% | 4 | 2.78 |
| 0 mol% | 5 mol% | 1 | 0.69 |
| 0 mol% | Dose/conc. reported | 4 | 2.78 |
| 0 mol% | Not specified | 13 | 9.03 |
| 0 mol% | Other | 8 | 5.56 |
| 0.1 mol% | 0 mol% | 2 | 1.39 |
| 0.1 mol% | 0.1 mol% | 4 | 2.78 |
| 0.1 mol% | 0.2 mol% | 2 | 1.39 |
| 0.1 mol% | 0.5 mol% | 4 | 2.78 |
| 0.1 mol% | Other | 2 | 1.39 |
| 0.2 mol% | 0 mol% | 2 | 1.39 |
| 0.2 mol% | 0.2 mol% | 4 | 2.78 |
| 0.5 mol% | 0 mol% | 4 | 2.78 |
| 0.5 mol% | 0.5 mol% | 5 | 3.47 |
| 0.5 mol% | Other | 2 | 1.39 |
| 0.5 mol% | Not specified | 1 | 0.69 |
| 1 mol% | 0 mol% | 4 | 2.78 |
| 1 mol% | 0.5 mol% | 1 | 0.69 |
| 1 mol% | 1 mol% | 7 | 4.86 |
| 5 mol% | 5 mol% | 1 | 0.69 |
| Dose/conc. reported | 0 mol% | 1 | 0.69 |
| Dose/conc. reported | Dose/conc. reported | 6 | 4.17 |
| Dose/conc. reported | Not specified | 1 | 0.69 |
| Not specified | 0 mol% | 6 | 4.17 |
| Not specified | 0.5 mol% | 1 | 0.69 |
| Not specified | Dose/conc. reported | 1 | 0.69 |
| Not specified | Not specified | 27 | 18.75 |
| Not specified | Other | 3 | 2.08 |
| Other | 0 mol% | 3 | 2.08 |
| Other | 0.5 mol% | 2 | 1.39 |
| Other | 1 mol% | 1 | 0.69 |
| Other | Other | 5 | 3.47 |
| Other | Not specified | 2 | 1.39 |
| Other | Dose/conc. reported | 2 | 1.39 |
| **Total** | | **144** | **100** |

**Table S3: Composition of the 39 lipid nanoparticle (LNP) formulations used in this study**. The table summarizes the molar composition of each formulation, including ionizable lipid, cholesterol, DSPC, DMG-PEG2000 and fluorescent lipid dye. Formulations were prepared using ALC-0315, MC3 or SM-102 as the ionizable lipid and DiI, DiD or DiR as the fluorescent lipid dye. Dye-free controls and dye-containing formulations with 0.1, 0.2, 0.3 or 0.5 mol% dye are included.

| LNP name | Base LNP composition (molar ratio, excluding dye) | Dye added on top (mol% of base total lipids) | Final mixture molar ratio (%, including dye) | | | |
| --- | --- | --- | --- | --- | --- | --- |
| | | | Ionizable lipid | Cholesterol | DSPC | $\text{DMG-PEG}_{2000}$ |
| ALC-Ctrl<br>MC3-Ctrl<br>SM102-Ctrl | Ionizable lipid 50%<br>Cholesterol 38.5%<br>DSPC 10%<br>$\text{DMG-PEG}_{2000}$ 1.5% | 0.0 % | 50.00 % | 38.50 % | 10.00 % | 1.5 % |
| AI0.1<br>MI0.1<br>SI0.1<br>AD0.1<br>MD0.1<br>SD0.1<br>AR0.1<br>MR0.1<br>SR0.1 | | 0.1 % | 49.95 % | 38.46 % | 9.99 % | 1.50 % |
| AI0.2<br>M0.2<br>SI0.2<br>AD0.2<br>MD0.2<br>SD0.2<br>AR0.2<br>MR0.2<br>SR0.2 | | 0.2 % | 49.90 % | 38.42 % | 9.98 % | 1.50 % |
| AI0.3<br>MI0.3<br>SI0.3<br>AD0.3<br>MD0.3<br>SD0.3<br>AR0.3<br>MR0.3<br>SR0.3 | | 0.3 % | 49.85 % | 38.38 % | 9.97 % | 1.50 % |
| AI0.5<br>MI0.5<br>SI0.5<br>AD0.5<br>MD0.5<br>SD0.5<br>AR0.5<br>MR0.5<br>SR0.5 | | 0.5 % | 49.75% | 38.31 % | 9.95 % | 1.49 % |

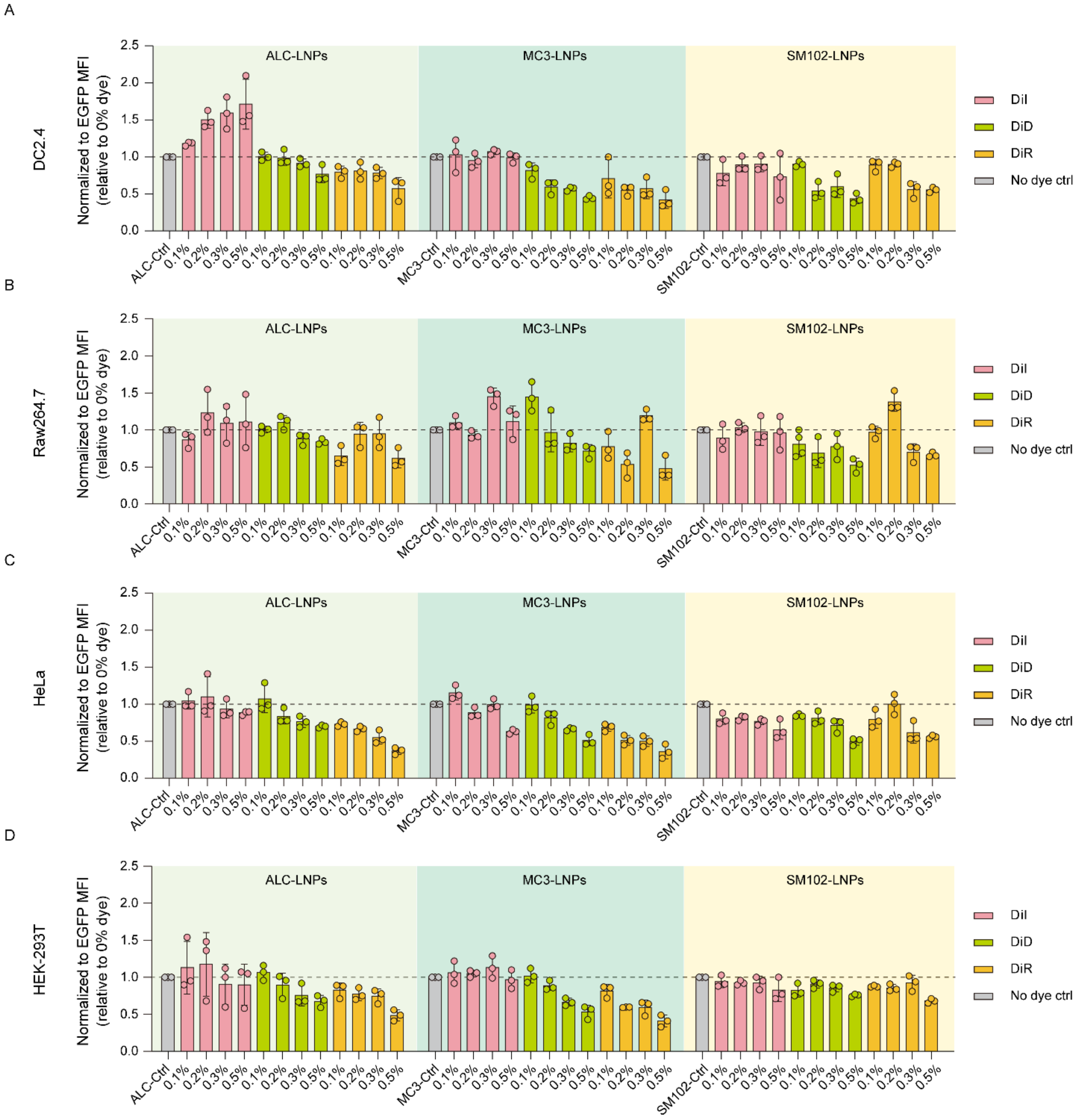


**Figure S2: Dye-free control-normalized EGFP expression profiles for the 39 LNP formulations across cell types**. EGFP expression was quantified in DC2.4, RAW264.7, HeLa and HEK-293T cells treated with the 39 EGFP mRNA-LNP formulations. EGFP mean fluorescence intensity (MFI) was background-subtracted using untransfected cells from the same cell line. Within each independent experimental batch, background-corrected EGFP MFI values were normalized to the corresponding dye-free control for each ionizable lipid background and cell type. Data are expressed as normalized EGFP MFI. Data are presented as mean ± SD (n = 3 independent experiments).

**Table S4: Pairwise comparisons of dye identity effects in DC2.4 and RAW264.7 cells.**

| Cell type | LNP type | Dye type | Comparison (A vs. B) | Summary | Adjusted P value | Δlog2(EGFP MFI) * |
|---|---|---|---|---|---|---|
| DC2.4 | ALC-LNPs | DiI | 0.0 % vs. 0.2 % | *** | 0.0005 | -0.59 |
| | | | 0.0 % vs. 0.5 % | **** | < 0.0001 | -0.76 |
| | | | 0.2 % vs. 0.5 % | ns | 0.4379 | -0.17 |
| | | DiD | 0.0 % vs. 0.2 % | ns | > 0.9999 | 0.02 |
| | | | 0.0 % vs. 0.5 % | ns | 0.3065 | 0.39 |
| | | | 0.2 % vs. 0.5 % | ns | 0.3752 | 0.37 |
| | | DiR | 0.0 % vs. 0.2 % | ns | 0.5755 | 0.31 |
| | | | 0.0 % vs. 0.5 % | ** | 0.0034 | 0.84 |
| | | | 0.2 % vs. 0.5 % | ns | 0.2822 | 0.53 |
| | MC3-LNPs | DiI | 0.0 % vs. 0.2 % | ns | 0.9999 | 0.08 |
| | | | 0.0 % vs. 0.5 % | ns | > 0.9999 | 0.02 |
| | | | 0.2 % vs. 0.5 % | ns | > 0.9999 | -0.06 |
| | | DiD | 0.0 % vs. 0.2 % | ** | 0.0013 | 0.76 |
| | | | 0.0 % vs. 0.5 % | **** | < 0.0001 | 1.15 |
| | | | 0.2 % vs. 0.5 % | ns | 0.7221 | 0.40 |
| | | DiR | 0.0 % vs. 0.2 % | *** | 0.0003 | 0.87 |
| | | | 0.0 % vs. 0.5 % | **** | < 0.0001 | 1.28 |
| | | | 0.2 % vs. 0.5 % | ns | 0.8580 | 0.41 |
| | SM102-LNPs | DiI | 0.0 % vs. 0.2 % | ns | 0.9679 | 0.16 |
| | | | 0.0 % vs. 0.5 % | ns | 0.0904 | 0.55 |
| | | | 0.2 % vs. 0.5 % | ns | 0.6500 | 0.38 |
| | | DiD | 0.0 % vs. 0.2 % | *** | 0.0005 | 0.90 |
| | | | 0.0 % vs. 0.5 % | **** | < 0.0001 | 1.21 |
| | | | 0.2 % vs. 0.5 % | ns | 0.9604 | 0.31 |
| | | DiR | 0.0 % vs. 0.2 % | ns | 0.9743 | 0.15 |
| | | | 0.0 % vs. 0.5 % | *** | 0.0007 | 0.85 |
| | | | 0.2 % vs. 0.5 % | * | 0.0121 | 0.69 |
| Raw264.7 | ALC-LNPs | DiI | 0.0 % vs. 0.2 % | ns | 0.6456 | -0.27 |
| | | | 0.0 % vs. 0.5 % | ns | 0.9967 | -0.09 |
| | | | 0.2 % vs. 0.5 % | ns | 0.9898 | 0.18 |
| | | DiD | 0.0 % vs. 0.2 % | ns | 0.9975 | -0.14 |
| | | | 0.0 % vs. 0.5 % | ns | 0.9397 | 0.25 |
| | | | 0.2 % vs. 0.5 % | ns | 0.4632 | 0.39 |
| | | DiR | 0.0 % vs. 0.2 % | ns | > 0.9999 | 0.10 |
| | | | 0.0 % vs. 0.5 % | ns | 0.0771 | 0.72 |
| | | | 0.2 % vs. 0.5 % | ns | 0.1971 | 0.62 |
| | MC3-LNPs | DiI | 0.0 % vs. 0.2 % | ns | 0.9996 | 0.11 |
| | | | 0.0 % vs. 0.5 % | ns | 0.9808 | -0.14 |
| | | | 0.2 % vs. 0.5 % | ns | 0.7121 | -0.24 |
| | | DiD | 0.0 % vs. 0.2 % | ns | > 0.9999 | 0.08 |
| | | | 0.0 % vs. 0.5 % | ns | 0.1590 | 0.50 |
| | | | 0.2 % vs. 0.5 % | ns | 0.2880 | 0.41 |
| | | DiR | 0.0 % vs. 0.2 % | ** | 0.0028 | 0.96 |
| | | | 0.0 % vs. 0.5 % | *** | 0.0008 | 1.11 |
| | | | 0.2 % vs. 0.5 % | ns | > 0.9999 | 0.14 |
| | SM102-LNPs | DiI | 0.0 % vs. 0.2 % | ns | > 0.9999 | -0.04 |
| | | | 0.0 % vs. 0.5 % | ns | > 0.9999 | 0.08 |
| | | | 0.2 % vs. 0.5 % | ns | 0.9996 | 0.12 |
| | | DiD | 0.0 % vs. 0.2 % | ns | 0.0743 | 0.58 |
| | | | 0.0 % vs. 0.5 % | ** | 0.0014 | 0.95 |
| | | | 0.2 % vs. 0.5 % | ns | 0.7969 | 0.37 |
| | | DiR | 0.0 % vs. 0.2 % | * | 0.0159 | -0.46 |
| | | | 0.0 % vs. 0.5 % | * | 0.0441 | 0.59 |
| | | | 0.2 % vs. 0.5 % | **** | < 0.0001 | 1.05 |

Δlog2(MFI) values were calculated as log2(MFI_A) − log2(MFI_B), where A and B denote the conditions specified in the comparison.
A Δlog2(MFI) of +1 corresponds to a 2-fold increase in EGFP expression, whereas −1 corresponds to a 2-fold decrease.

**Table S5: Pairwise comparisons testing dye identity effects in HeLa and HEK-293T cells.**

| Cell type | LNP type | Dye type | Comparison (A vs. B) | Summary | Adjusted P value | Δlog2(EGFP MFI) * |
|---|---|---|---|---|---|---|
| HeLa | ALC-LNPs | DiI | 0.0 % vs. 0.2 % | ns | 0.9449 | -0.11 |
| | | | 0.0 % vs. 0.5 % | ns | 0.8671 | 0.18 |
| | | | 0.2 % vs. 0.5 % | ns | 0.1556 | 0.29 |
| | | DiD | 0.0 % vs. 0.2 % | ns | 0.4658 | 0.27 |
| | | | 0.0 % vs. 0.5 % | * | 0.0114 | 0.51 |
| | | | 0.2 % vs. 0.5 % | ns | 0.7503 | 0.25 |
| | | DiR | 0.0 % vs. 0.2 % | ** | 0.0051 | 0.59 |
| | | | 0.0 % vs. 0.5 % | **** | < 0.0001 | 1.44 |
| | | | 0.2 % vs. 0.5 % | * | 0.0160 | 0.86 |
| | MC3-LNPs | DiI | 0.0 % vs. 0.2 % | ns | 0.3245 | 0.18 |
| | | | 0.0 % vs. 0.5 % | **** | < 0.0001 | 0.67 |
| | | | 0.2 % vs. 0.5 % | *** | 0.0005 | 0.49 |
| | | DiD | 0.0 % vs. 0.2 % | * | 0.0190 | 0.30 |
| | | | 0.0 % vs. 0.5 % | **** | < 0.0001 | 0.98 |
| | | | 0.2 % vs. 0.5 % | **** | < 0.0001 | 0.68 |
| | | DiR | 0.0 % vs. 0.2 % | **** | < 0.0001 | 0.97 |
| | | | 0.0 % vs. 0.5 % | **** | < 0.0001 | 1.51 |
| | | | 0.2 % vs. 0.5 % | ns | 0.0764 | 0.54 |
| | SM102-LNPs | DiI | 0.0 % vs. 0.2 % | ns | 0.0865 | 0.29 |
| | | | 0.0 % vs. 0.5 % | *** | 0.0001 | 0.62 |
| | | | 0.2 % vs. 0.5 % | ns | 0.1906 | 0.33 |
| | | DiD | 0.0 % vs. 0.2 % | ns | 0.0679 | 0.31 |
| | | | 0.0 % vs. 0.5 % | **** | < 0.0001 | 1.01 |
| | | | 0.2 % vs. 0.5 % | *** | 0.0004 | 0.70 |
| | | DiR | 0.0 % vs. 0.2 % | ns | > 0.9999 | 0.01 |
| | | | 0.0 % vs. 0.5 % | **** | < 0.0001 | 0.84 |
| | | | 0.2 % vs. 0.5 % | **** | < 0.0001 | 0.83 |
| HEK-293T | ALC-LNPs | DiI | 0.0 % vs. 0.2 % | ns | 0.9643 | -0.15 |
| | | | 0.0 % vs. 0.5 % | ns | 0.9995 | 0.21 |
| | | | 0.2 % vs. 0.5 % | ns | 0.6225 | 0.36 |
| | | DiD | 0.0 % vs. 0.2 % | ns | 0.9991 | 0.18 |
| | | | 0.0 % vs. 0.5 % | ns | 0.3938 | 0.57 |
| | | | 0.2 % vs. 0.5 % | ns | 0.8608 | 0.39 |
| | | DiR | 0.0 % vs. 0.2 % | ns | 0.8132 | 0.38 |
| | | | 0.0 % vs. 0.5 % | * | 0.0274 | 1.05 |
| | | | 0.2 % vs. 0.5 % | ns | 0.5750 | 0.67 |
| | MC3-LNPs | DiI | 0.0 % vs. 0.2 % | ns | 0.9986 | -0.07 |
| | | | 0.0 % vs. 0.5 % | ns | > 0.9999 | 0.05 |
| | | | 0.2 % vs. 0.5 % | ns | 0.9524 | 0.12 |
| | | DiD | 0.0 % vs. 0.2 % | ns | 0.7092 | 0.18 |
| | | | 0.0 % vs. 0.5 % | **** | < 0.0001 | 0.92 |
| | | | 0.2 % vs. 0.5 % | *** | 0.0002 | 0.75 |
| | | DiR | 0.0 % vs. 0.2 % | **** | < 0.0001 | 0.75 |
| | | | 0.0 % vs. 0.5 % | **** | < 0.0001 | 1.30 |
| | | | 0.2 % vs. 0.5 % | ns | 0.1163 | 0.56 |
| | SM102-LNPs | DiI | 0.0 % vs. 0.2 % | ns | 0.8744 | 0.11 |
| | | | 0.0 % vs. 0.5 % | * | 0.0328 | 0.29 |
| | | | 0.2 % vs. 0.5 % | ns | 0.5449 | 0.18 |
| | | DiD | 0.0 % vs. 0.2 % | ns | 0.6817 | 0.14 |
| | | | 0.0 % vs. 0.5 % | ** | 0.0010 | 0.40 |
| | | | 0.2 % vs. 0.5 % | ns | 0.0810 | 0.26 |
| | | DiR | 0.0 % vs. 0.2 % | ns | 0.1237 | 0.22 |
| | | | 0.0 % vs. 0.5 % | **** | < 0.0001 | 0.56 |
| | | | 0.2 % vs. 0.5 % | * | 0.0281 | 0.33 |

Δlog2(MFI) values were calculated as log2(MFI_A) − log2(MFI_B), where A and B denote the conditions specified in the comparison.
A Δlog2(MFI) of +1 corresponds to a 2-fold increase in EGFP expression, whereas −1 corresponds to a 2-fold decrease.

**Table S6: Pairwise comparisons of dye molar percentage effects in DC2.4 and RAW264.7 cells.**

| Cell type | LNP type | Dye % | Comparison (A vs. B) | Summary | Adjusted P value | Δlog2(EGFP MFI) * |
|---|---|---|---|---|---|---|
| DC2.4 | ALC-LNPs | 0.2% | DiI vs. DiD | **** | < 0.0001 | 0.23 |
| | | | DiI vs. DiR | **** | < 0.0001 | 0.57 |
| | | | DiD vs. DiR | ns | 0.2768 | 0.29 |
| | | 0.5% | DiI vs. DiD | **** | < 0.0001 | 1.15 |
| | | | DiI vs. DiR | **** | < 0.0001 | 1.60 |
| | | | DiD vs. DiR | ns | 0.2090 | 0.46 |
| | MC3-LNPs | 0.2% | DiI vs. DiD | ** | 0.0017 | 0.68 |
| | | | DiI vs. DiR | *** | 0.0004 | 0.79 |
| | | | DiD vs. DiR | ns | 0.9247 | 0.13 |
| | | 0.5% | DiI vs. DiD | **** | < 0.0001 | 1.13 |
| | | | DiI vs. DiR | **** | < 0.0001 | 1.26 |
| | | | DiD vs. DiR | ns | 0.9883 | 0.13 |
| | SM102-LNPs | 0.2% | DiI vs. DiD | ** | 0.0028 | 0.74 |
| | | | DiI vs. DiR | ns | > 0.9999 | -0.01 |
| | | | DiD vs. DiR | ** | 0.0025 | -0.75 |
| | | 0.5% | DiI vs. DiD | * | 0.0130 | 0.66 |
| | | | DiI vs. DiR | ns | 0.2112 | 0.30 |
| | | | DiD vs. DiR | ns | 0.5283 | -0.36 |
| Raw264.7 | ALC-LNPs | 0.2% | DiI vs. DiD | ns | 0.7320 | 0.13 |
| | | | DiI vs. DiR | ns | 0.1206 | 0.37 |
| | | | DiD vs. DiR | ns | 0.5695 | 0.24 |
| | | 0.5% | DiI vs. DiD | ns | 0.1623 | 0.34 |
| | | | DiI vs. DiR | ** | 0.0031 | 0.81 |
| | | | DiD vs. DiR | ns | 0.2908 | 0.47 |
| | MC3-LNPs | 0.2% | DiI vs. DiD | ns | 0.9842 | -0.03 |
| | | | DiI vs. DiR | ** | 0.0045 | 0.85 |
| | | | DiD vs. DiR | ** | 0.0019 | 0.88 |
| | | 0.5% | DiI vs. DiD | ** | 0.0042 | 0.64 |
| | | | DiI vs. DiR | **** | < 0.0001 | 1.25 |
| | | | DiD vs. DiR | ns | 0.1394 | 0.61 |
| | SM102-LNPs | 0.2% | DiI vs. DiD | * | 0.0115 | 0.62 |
| | | | DiI vs. DiR | ** | 0.0099 | 0.42 |
| | | | DiD vs. DiR | **** | < 0.0001 | 1.04 |
| | | 0.5% | DiI vs. DiD | ** | 0.0011 | 0.87 |
| | | | DiI vs. DiR | * | 0.0308 | 0.51 |
| | | | DiD vs. DiR | ns | 0.5111 | -0.36 |

Δlog2(MFI) values were calculated as log2(MFI_A) − log2(MFI_B), where A and B denote the conditions specified in the comparison.
A Δlog2(MFI) of +1 corresponds to a 2-fold increase in EGFP expression, whereas −1 corresponds to a 2-fold decrease.

**Table S7: Pairwise comparisons of dye molar percentage effects in HeLa and HEK-293T cells.**

| Cell type | LNP type | Dye % | Comparison (A vs. B) | Summary | Adjusted P value | Δlog2(EGFP MFI) * |
|---|---|---|---|---|---|---|
| HeLa | ALC-LNPs | 0.2% | DiI vs. DiD | * | 0.0121 | 0.38 |
| | | | DiI vs. DiR | **** | < 0.0001 | 0.70 |
| | | | DiD vs. DiR | ns | 0.1715 | 0.32 |
| | | 0.5% | DiI vs. DiD | ns | 0.1162 | 0.33 |
| | | | DiI vs. DiR | **** | < 0.0001 | 1.26 |
| | | | DiD vs. DiR | ** | 0.0017 | 0.93 |
| | MC3-LNPs | 0.2% | DiI vs. DiD | ns | 0.5356 | 0.12 |
| | | | DiI vs. DiR | **** | < 0.0001 | 0.79 |
| | | | DiD vs. DiR | **** | < 0.0001 | 0.38 |
| | | 0.5% | DiI vs. DiD | ns | 0.0975 | 0.31 |
| | | | DiI vs. DiR | **** | < 0.0001 | 0.84 |
| | | | DiD vs. DiR | * | 0.0274 | 0.53 |
| | SM102-LNPs | 0.2% | DiI vs. DiD | ns | 0.9995 | 0.02 |
| | | | DiI vs. DiR | * | 0.0268 | -0.28 |
| | | | DiD vs. DiR | * | 0.0209 | -0.30 |
| | | 0.5% | DiI vs. DiD | ns | 0.0615 | 0.39 |
| | | | DiI vs. DiR | ns | 0.3855 | 0.22 |
| | | | DiD vs. DiR | ns | 0.7155 | -0.17 |
| HEK-293T | ALC-LNPs | 0.2% | DiI vs. DiD | ns | 0.2352 | 0.33 |
| | | | DiI vs. DiR | * | 0.0463 | 0.53 |
| | | | DiD vs. DiR | ns | 0.3712 | 0.20 |
| | | 0.5% | DiI vs. DiD | ns | 0.4207 | 0.36 |
| | | | DiI vs. DiR | * | 0.0399 | 0.84 |
| | | | DiD vs. DiR | ns | 0.5558 | 0.48 |
| | MC3-LNPs | 0.2% | DiI vs. DiD | ns | 0.0778 | 0.25 |
| | | | DiI vs. DiR | **** | < 0.0001 | 0.81 |
| | | | DiD vs. DiR | *** | 0.0008 | 0.57 |
| | | 0.5% | DiI vs. DiD | **** | < 0.0001 | 0.87 |
| | | | DiI vs. DiR | **** | < 0.0001 | 1.25 |
| | | | DiD vs. DiR | ns | 0.6622 | 0.38 |
| | SM102-LNPs | 0.2% | DiI vs. DiD | ns | 0.9864 | 0.03 |
| | | | DiI vs. DiR | ns | 0.5025 | 0.11 |
| | | | DiD vs. DiR | ns | 0.7050 | 0.09 |
| | | 0.5% | DiI vs. DiD | ns | 0.5025 | 0.11 |
| | | | DiI vs. DiR | * | 0.0336 | 0.27 |
| | | | DiD vs. DiR | ns | 0.4254 | 0.15 |

Δlog2(MFI) values were calculated as log2(MFI_A) − log2(MFI_B), where A and B denote the conditions specified in the comparison.
A Δlog2(MFI) of +1 corresponds to a 2-fold increase in EGFP expression, whereas −1 corresponds to a 2-fold decrease.

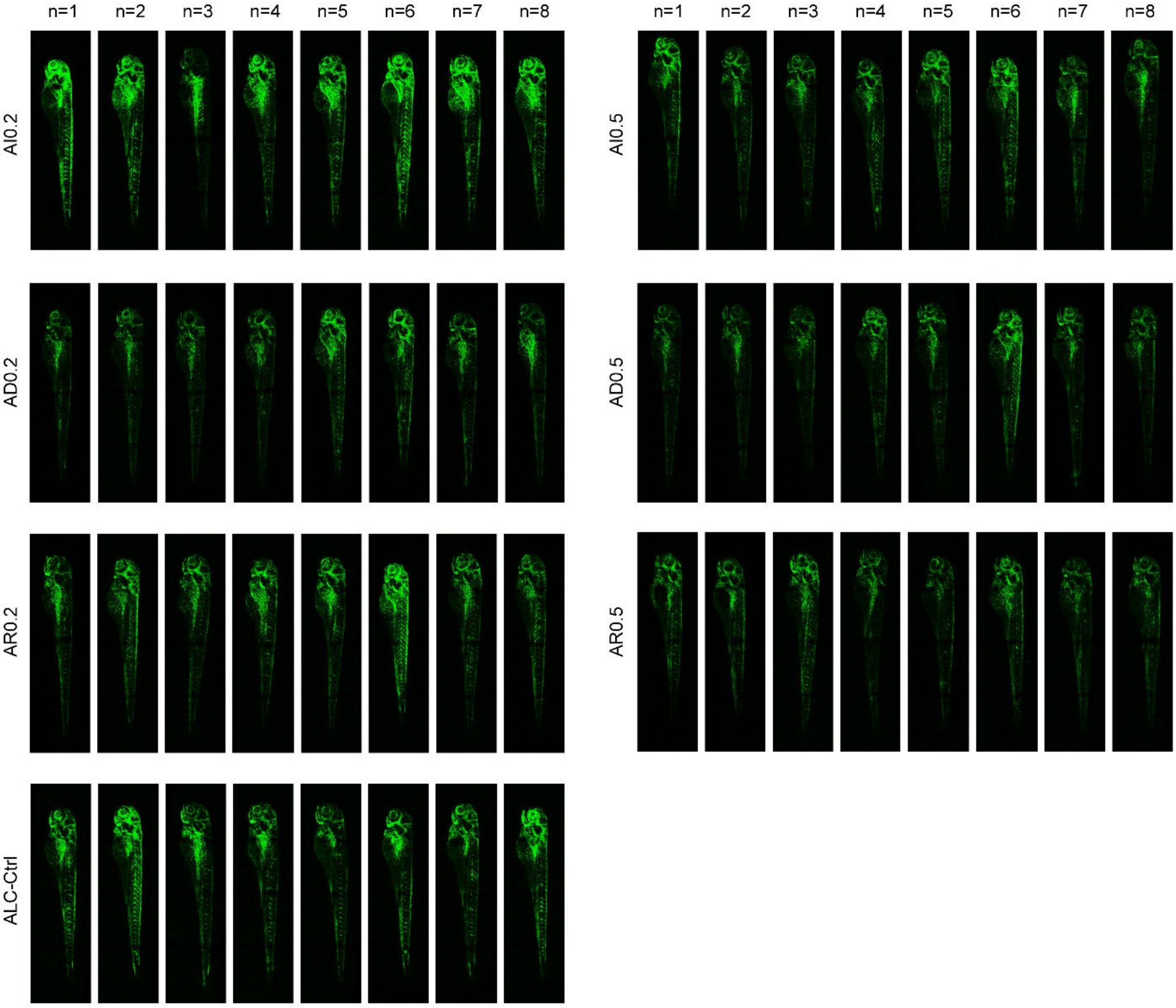


**Figure S3. Individual confocal images of EGFP expression in zebrafish embryos treated with ALC-0315-based LNPs.** EGFP mRNA-LNPs containing DiI, DiD or DiR at 0.2 or 0.5 mol%, together with the corresponding dye-free control (ALC-Ctrl), were injected into the duct of Cuvier of 3-day-post-fertilization (dpf) zebrafish embryos at an injection volume of 2 nL and an mRNA concentration of 150 μg/mL. Whole-body EGFP fluorescence (green) was imaged by confocal microscopy at 24 h post-injection. Individual images of all eight embryos per formulation are shown.

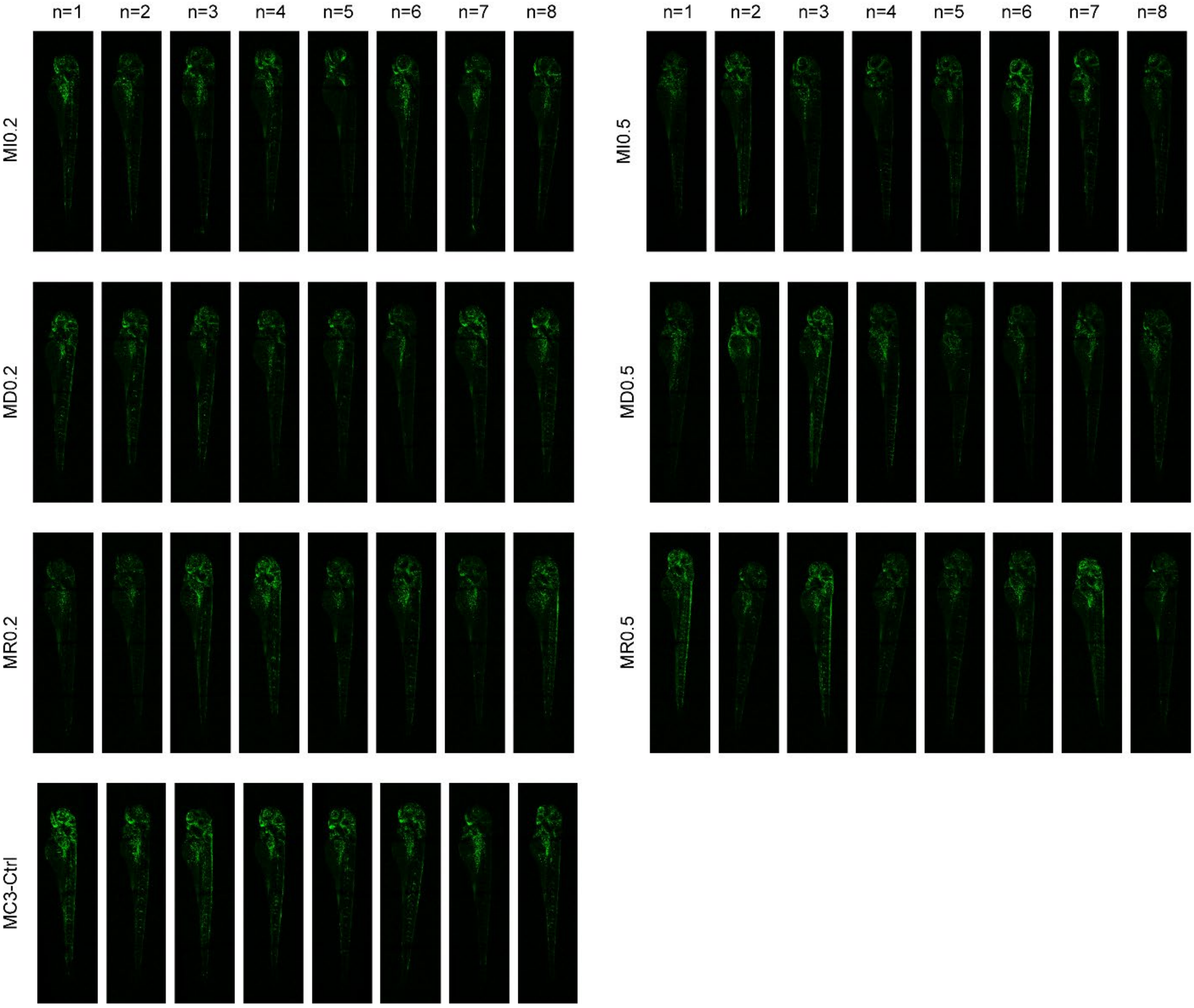


**Figure S4. Figure S4. Individual confocal images of EGFP expression in zebrafish embryos treated with MC3-based LNPs.** EGFP mRNA-LNPs containing DiI, DiD or DiR at 0.2 or 0.5 mol%, together with the corresponding dye-free control (MC3-Ctrl), were injected into the duct of Cuvier of 3-day-post-fertilization (dpf) zebrafish embryos at an injection volume of 2 nL and an mRNA concentration of 150 µg/mL. Whole-body EGFP fluorescence (green) was imaged by confocal microscopy at 24 h post-injection. Individual images of all eight embryos per formulation are shown.

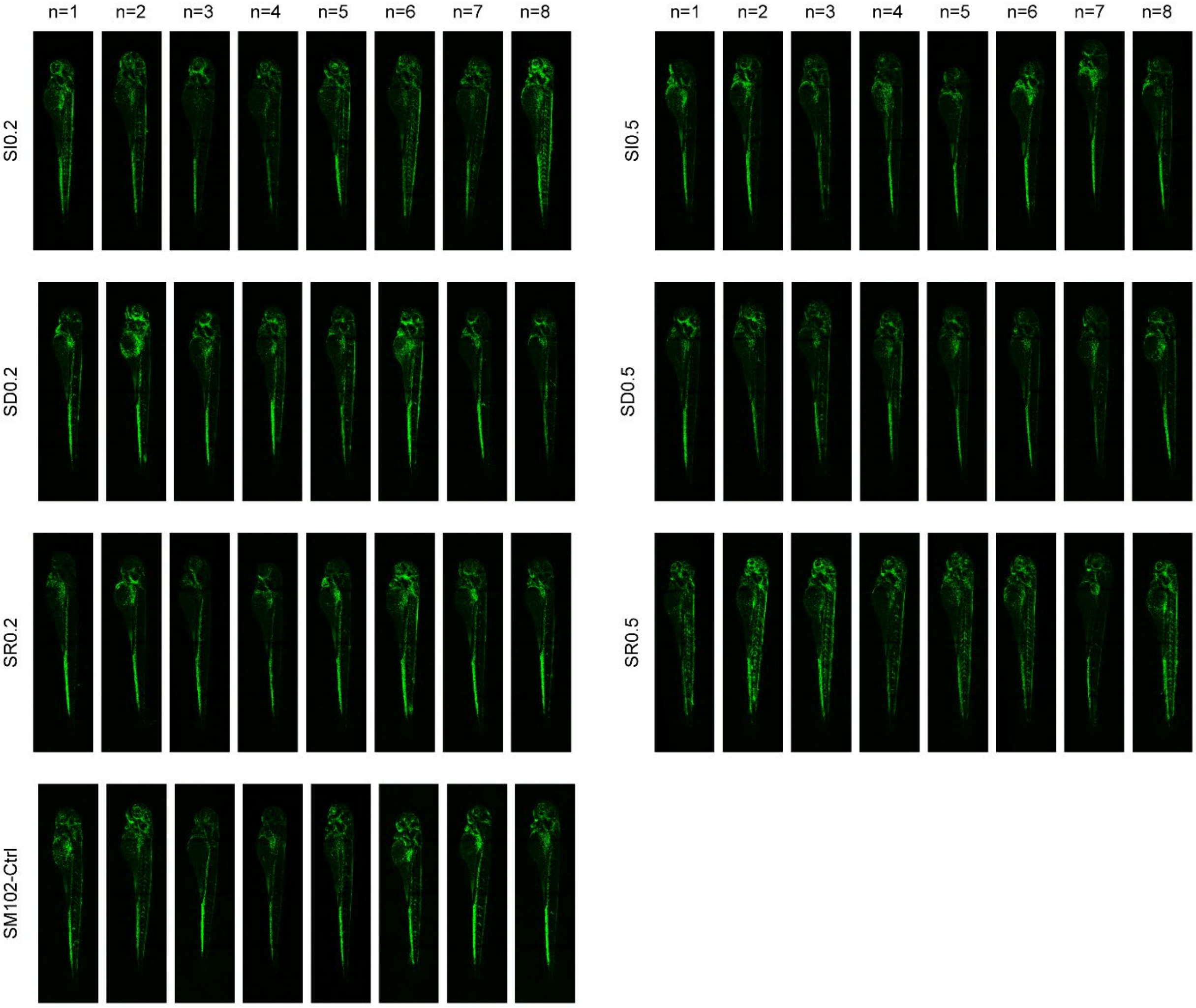


**Figure S5. Individual confocal images of EGFP expression in zebrafish embryos treated with SM-102-based LNPs.** EGFP mRNA-LNPs containing DiI, DiD or DiR at 0.2 or 0.5 mol%, together with the corresponding dye-free control (SM-102-Ctrl), were injected into the duct of Cuvier of 3-day-post-fertilization (dpf) zebrafish embryos at an injection volume of 2 nL and an mRNA concentration of 150 μg/mL. Whole-body EGFP fluorescence (green) was imaged by confocal microscopy at 24 h post-injection. Individual images of all eight embryos per formulation are shown.

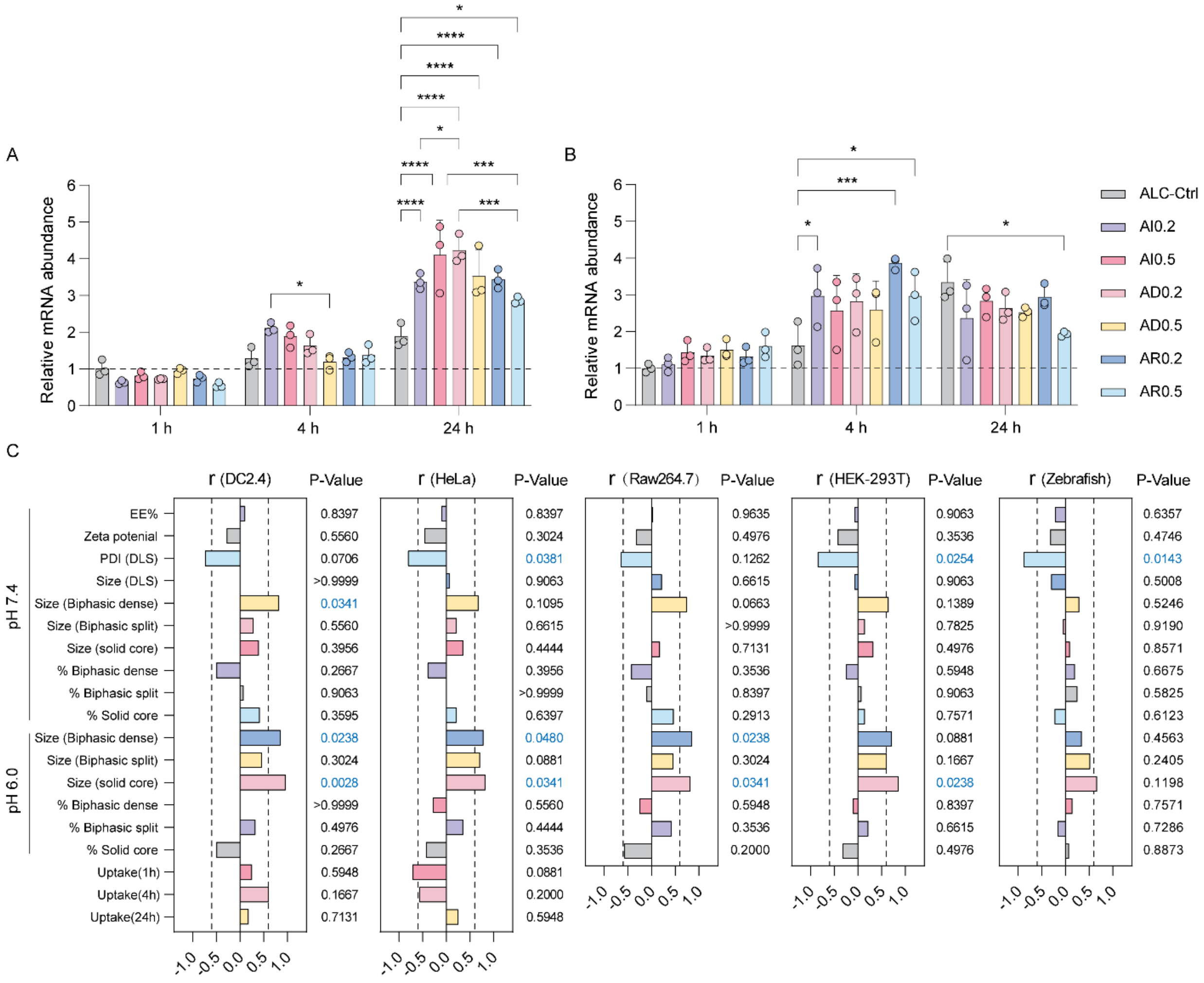


**Figure S6. Time-dependent cellular EGFP mRNA abundance and exploratory correlations with functional EGFP expression.** (**A, B**) Relative EGFP mRNA abundance in DC2.4 (**A**) and HeLa (**B**) cells at 1, 4 and 24 h following treatment with dye-free or dye-labeled ALC-0315 LNPs. For each cell line, all measurements were normalized to the ALC-Ctrl group at 1 h to visualize changes in mRNA abundance over time. Data are presented as mean ± SD. Statistical comparisons were performed using two-way ANOVA followed by Tukey's multiple comparisons test; $*P \leq 0.05$, $**P \leq 0.01$, $***P \leq 0.001$, $****P \leq 0.0001$. (**C**) Exploratory Spearman correlations between LNP physicochemical properties, cryo-TEM-derived morphology metrics or cellular EGFP mRNA abundance and EGFP expression in DC2.4, RAW264.7, HeLa and HEK-293T cells and zebrafish embryos. Cellular EGFP mRNA abundance measured at 1, 4 and 24 h was correlated with EGFP expression at 24 h in the corresponding cell line. Each analysis included seven ALC-0315-based formulations. Bars indicate Spearman correlation coefficients (r), and corresponding unadjusted two-sided P values are shown. Dashed lines indicate $r = -0.6$ and $+0.6$. FDR-adjusted q values were calculated using the two-stage Benjamini–Krieger–Yekutieli procedure and are provided in Table S8.

**Table S8. FDR-adjusted q values for exploratory Spearman correlations between LNP properties and EGFP expression.** Spearman correlations were calculated between 16 physicochemical properties and EGFP expression in DC2.4, Raw264.7, Hela, HEK-293T and zebrafish using seven ALC-0315 LNP formulations. Within each biological model, the 16 two-sided P values were adjusted for multiple comparisons using the two-stage step-up method of Benjamini, Krieger and Yekutieli in GraphPad Prism at a target false discovery rate (FDR) of 5%. All q values exceeded 0.05, and no correlation was considered significant.

| Parameter | DC2.4 | Hela | Raw264.7 | HEK-293T | Zebrafish |
|---|---|---|---|---|---|
| pH7.4-EE% | 1.0000 | 0.9854 | 1.0000 | 0.9516 | 0.9650 |
| pH7.4-Zeta potenial | 0.8476 | 0.7388 | 0.8360 | 0.9516 | 0.9650 |
| pH7.4-PDI (DLS) | 0.3521 | 0.3192 | 0.5300 | 0.2134 | 0.2402 |
| pH7.4-Size (DLS) | 1.0000 | 1.0000 | 0.9215 | 0.9516 | 0.9650 |
| pH7.4-Size (Biphasic dense) | 0.2268 | 0.3641 | 0.3713 | 0.5601 | 0.9650 |
| pH7.4-Size (Biphasic split) | 0.8476 | 0.8248 | 1.0000 | 0.9516 | 0.9650 |
| pH7.4-Size (solid core) | 0.7892 | 0.7388 | 0.9215 | 0.9516 | 0.9650 |
| pH7.4-% Biphasic dense | 0.7541 | 0.7388 | 0.6601 | 0.9516 | 0.9650 |
| pH7.4-% Biphasic split | 1.0000 | 1.0000 | 1.0000 | 0.9516 | 0.9650 |
| pH7.4-% Solid core | 0.7892 | 0.8248 | 0.6601 | 0.9516 | 0.9650 |
| pH6.0-Size (Biphasic dense) | 0.2268 | 0.3192 | 0.2864 | 0.4934 | 0.9650 |
| pH6.0-Size (Biphasic split) | 0.7541 | 0.3515 | 0.6601 | 0.5601 | 0.9650 |
| pH6.0-Size (solid core) | 0.0559 | 0.3192 | 0.2864 | 0.2134 | 0.9650 |
| pH6.0-% Biphasic dense | 1.0000 | 0.8248 | 0.9084 | 0.9516 | 0.9650 |
| pH6.0-% Biphasic split | 0.8476 | 0.7388 | 0.6601 | 0.9516 | 0.9650 |
| pH6.0-% Solid core | 0.7541 | 0.7388 | 0.6601 | 0.9516 | 0.9650 |
| Uptake (1 h) | 0.8476 | 0.3515 | NA | NA | NA |
| Uptake (4 h) | 0.6651 | 0.5700 | NA | NA | NA |
| Uptake (24 h) | 0.9484 | 0.8248 | NA | NA | NA |

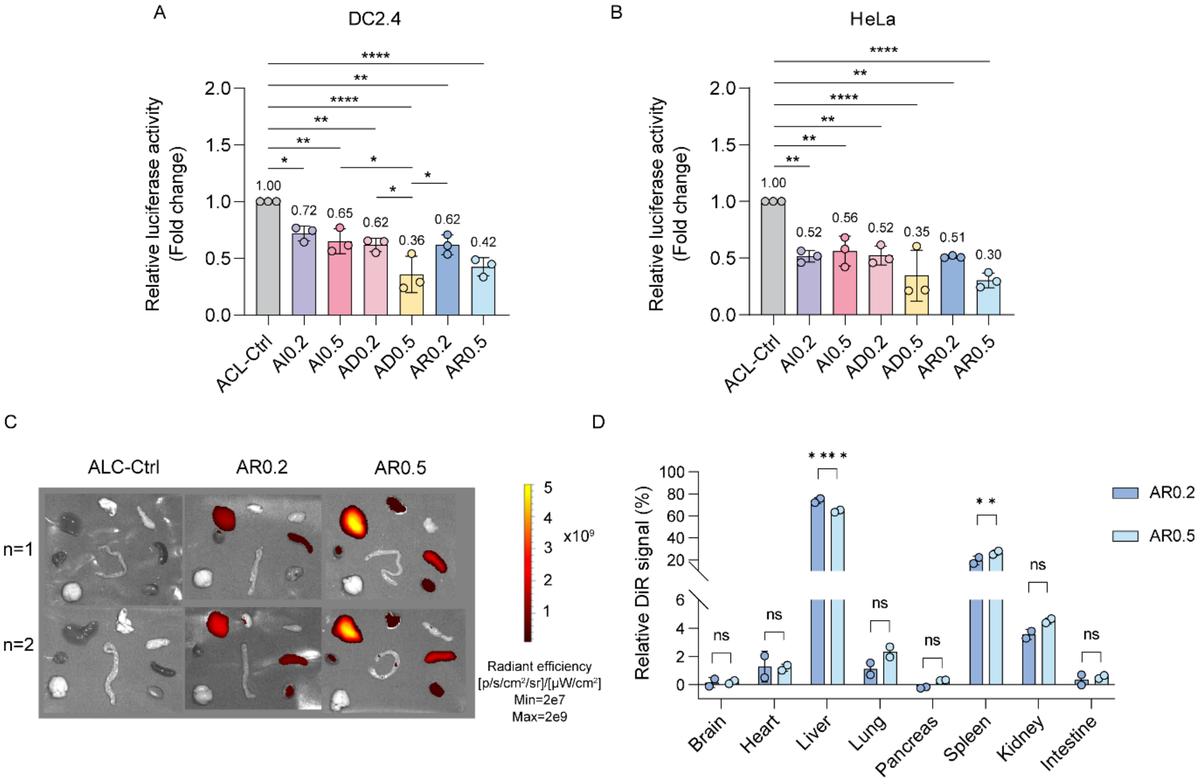


**Figure S7. Dye-dependent expression with Fluc mRNA-LNPs in vitro and relative organ fluorescence distribution of DiR-labeled LNPs.** (**A**) Relative luciferase activity in DC2.4 (A) and HeLa (B) cells treated with ALC-0315-based Fluc mRNA-LNPs containing 0, 0.2, or 0.5 mol% DiI, DiD, or DiR. Luciferase activity was normalized to the corresponding dye-free ALC-Ctrl formulation within each independent experiment. Data are presented as mean ± SD (n = 3 independent experiments). Statistical comparisons were performed using one-way ANOVA for each cell line with Tukey multiple comparison test. (**B**) *Ex vivo* fluorescence images of collected organs from mice treated with ALC-Ctrl, AR0.2, or AR0.5 LNPs. DiR fluorescence was quantified only in the AR0.2 and AR0.5 groups. (**C**) Relative fluorescence distribution of AR0.2 and AR0.5 among the collected tissue samples, calculated from background-corrected average radiant efficiency. For each mouse, the signal of each tissue was normalized to the sum of the signals across all collected tissues and expressed as a percentage. Data are presented as mean ± SD (n = 2 mice per group). Statistical comparisons between AR0.2 and AR0.5 for each tissue were performed using Two-way ANOVA with Šídák’s multiple comparisons test. ns, not significant; ****$P \le 0.0001$, ***$P \le 0.001$, **$P \le 0.01$, *$P \le 0.05$.
